# Growth-driven advective ejection protects genetically susceptible biofilms from antibiotics and antiseptics

**DOI:** 10.64898/2026.12.29.777382

**Authors:** Witold Postek, Logan Rolls, Sivaramesh Wigneshweraraj, Ravinash Krishna Kumar

**Affiliations:** Department of Infectious Disease, Imperial College London, Sir Alexander Fleming Building, London, United Kingdom, SW7 2AZ; Imperial Centre for Engineering Biology, Imperial College London, South Kensington Campus, London, United Kingdom, SW7 2AZ; Centre for Bacterial Resistance Biology, Imperial College London, Flowers Building, London, United Kingdom, SW7 2AZ

## Abstract

Bacteria susceptible to antimicrobials can survive treatment while in biofilms^1^, which is attributed to hindered drug diffusion^2^ and to physiology of deep-lying cells^3,4^. Antimicrobial transport models treat biofilms as static^5,6^, because growth-driven advection^7,8^ is too slow to transport unbound antimicrobials^9,10^. However, antimicrobials bound to cells^11,12^ no longer diffuse freely but move with the growing biomass. Here we show that growth-driven advection ejects antimicrobials, granting reversible protection that we term advective ejection. In dead-end microfluidic wells under continuous polymyxin B exposure, hundreds of growing *Escherichia coli* biofilms held killing fronts for days at a stable depth that scaled linearly with antibiotic concentration. Arresting biomass motion (mechanically or metabolically) let antimicrobials penetrate further and eradicate biofilms, whereas restarting motion restored protection, even in bacterial communities lacking biofilm determinants curli or cellulose. We observed advective ejection of the antiseptic chlorhexidine, but not of kanamycin, consistent with cells binding different quantities of these antimicrobials. Because advective ejection acts directionally, polymyxin B applied from the well bottom killed the growing deep-lying cells unreachable from the main channel, so protection is set by the transport path, not by cell state. Thus, binding turns growth-driven advection into a major transport process, which expanding biomass models should consider.

---

Biofilms are bacterial or archaeal communities embedded in a self-produced extracellular matrix^13,14^ that house 40-80 % of bacteria and archaea on Earth^15^. Many grow in confined spaces like soil pores^16–18^, human skin pores^19^, intestinal crypts in inflammatory bowel disease^20^, tonsillar crypts^21,22^, periodontal pockets^23^, wound beds^24^, or catheter lumens^25^. There, biofilms can survive antimicrobial treatment even when their cells are genetically susceptible, which makes confined biofilms a major medical problem^1^. This non-genetic protection is often attributed to nutrient and gas gradients that slow the growth of interior cells and grant them tolerance or persistence^3,4,26–28^, to inducible adaptations that protect the fastest growing cells^29–31^, or to interactions of diffusing antimicrobials with extracellular matrix components that hinder their penetration^32–34^. In all of these, the antimicrobial arrives by diffusion, and the biofilm either binds it or changes how its cells respond; the motion of the biomass itself plays no part^2,6,12^.

Biofilms, however, are not static. Advances in single-cell imaging have made it possible to track individual cells within growing biofilms^35–38^, revealing that growing biomass itself moves collectively^7,8,39^ in ways that can be described using concepts from fluid dynamics^40,41^ and, for densely packed rod-shaped cells, liquid crystal theory^42–44^. It has been shown that biofilms proliferating in confinement push cells out directionally^7,8^, causing growth-driven advection of cells. Theoretical models of transport in biofilms have described growth-driven advection of biomass for decades^45,46^; however, the flux of molecules induced by this growth was considered negligibly small compared with the diffusive transport of these molecules^9,47^, because biomass grows over hours to days whereas molecules diffuse within minutes^10^ and fluid convection within densely packed cell clusters is likewise negligible^2,48^. Biofilm models have since treated molecular solute transport as purely diffusive^6,49^ and advection was only applied to transport of particulates^50^. However, a bound antimicrobial does not diffuse freely, but rather moves with the biomass that binds it, and a single bacterium binds on the order of 10⁶ polymyxin B molecules at saturation^11,51,52^. Binding to a fixed pool of sites retards penetration only until those sites are saturated, so a stable antimicrobial concentration profile across a biofilm requires new binding sites to be supplied^5^. A growing biofilm supplies such new sites and carries the bound ones outwards. We therefore asked whether this outward flux of bound antimicrobial can slow the inward diffusion of lethal concentrations enough to grant the biofilm survival.

Here we used microfluidic dead-end wells that mimic the topology of a pore or crypt, in which biomass flows along a single axis towards a main channel with a continuous antimicrobial source, to image hundreds of *Escherichia coli* biofilms for days. Under polymyxin B or the antiseptic chlorhexidine, biofilms held a killing front for days at a stable depth which scaled linearly with polymyxin B concentration. Arresting biomass motion let the front advance and restarting it pushed the front back repeatedly. Motion stopped for hours when the biofilm tore and the biomass recoiled, with no change in medium, and for longer when a switch of nitrogen or carbon source slowed growth. Sustained motion arrest led to biofilm eradication. We term this protection mechanism advective ejection. Advective ejection did not extend to kanamycin, for which cells are a much smaller sink, identifying binding capacity rather than mode of antimicrobial action as the deciding factor. Advective ejection did not require the extracellular matrix polymers curli or cellulose, showing that the cells themselves are a large enough sink for polymyxin B to permit advective ejection. However, it did depend on cells being densely packed, as otherwise the free antimicrobial could migrate through the spaces between cells. Because ejection is directional, polymyxin B supplied from the well bottom, along the direction of biomass flow, killed the actively growing deeply residing cells that the same antibiotic never reached from the main channel; the rest of the biofilm kept growing, therefore protection is set by the transport path rather than by the state of the cells. We find that binding turns growth-driven advection from a negligible into a decisive transport mechanism of molecules within expanding biomass, deciding life or death of the population even when the rate of advection is slower than the rate of diffusion of the free antimicrobial.

## Results

### Growing biofilms hold a killing front

To study growth-driven transport of antimicrobials statistically, we imaged hundreds of confined biofilms in parallel for hundreds of hours. In each channel of a microfluidic device, 36 dead-end wells (190 µm long, 10 µm high) open into a main channel that delivers nutrients (Fig. 1a; Extended Data Fig. 1a; Methods); the wells hold multilayered biofilms (about 10 cell layers) that are thin enough for quantitative epifluorescence imaging. We grew biofilms of *E. coli* AR3110, which produces curli and cellulose^53^, the polymers that make up the majority of the dry mass of an *E. coli* biofilm matrix^54^, and of the uropathogenic strain CFT073.

**Fig. 1.**
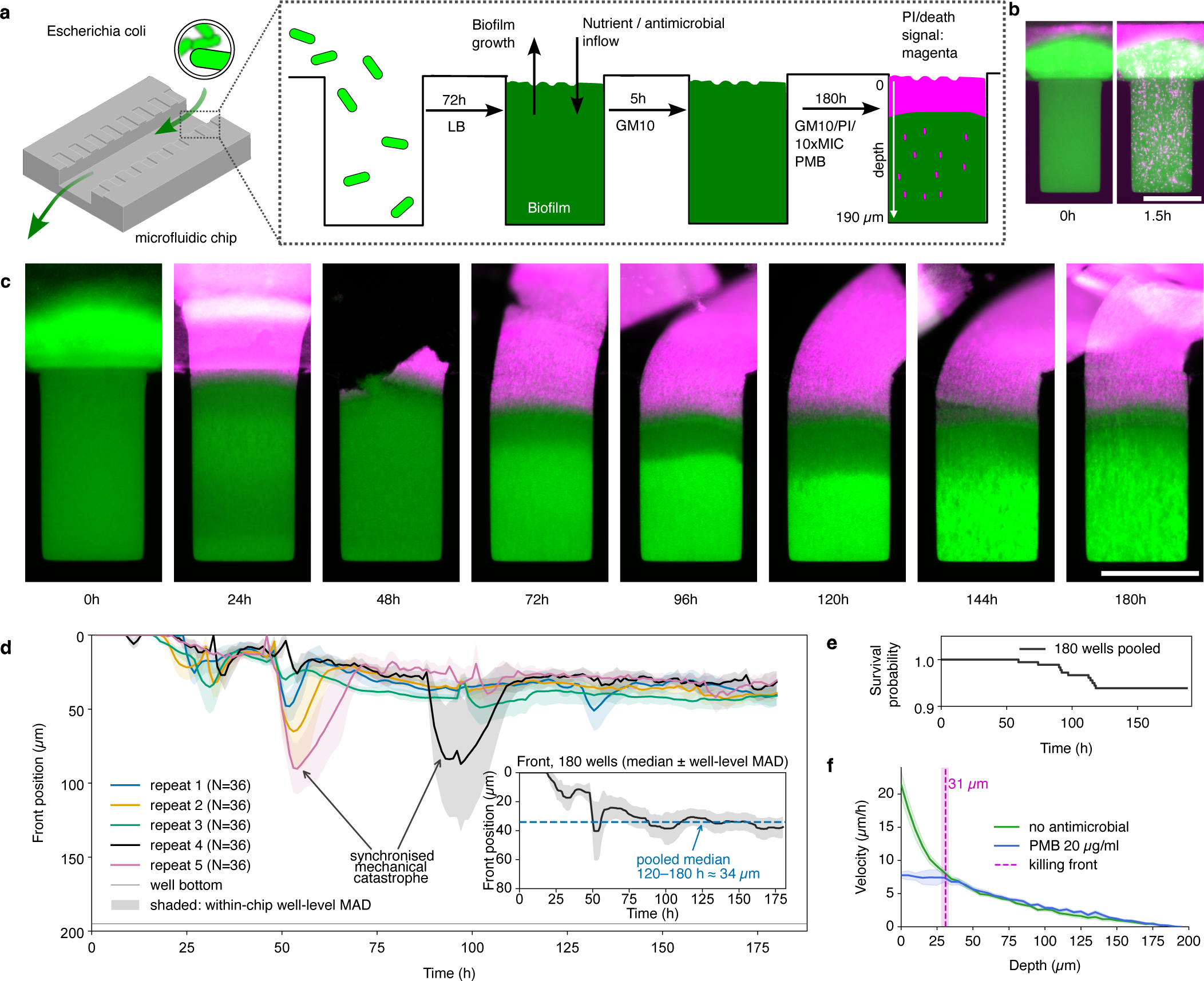
Polymyxin B fails to eradicate growing E. coli biofilms, whose killing front stabilises at a shallow depth. **a**, A schematic of the microfluidic device and timeline of the experiment. A main channel (44 µm high) is lined by dead-end wells (10 µm high; 190 µm long). Medium flow delivers nutrients, polymyxin B (20 µg ml⁻¹, 10× planktonic MIC) and propidium iodide (PI), and removes biomass extruded from the wells. White arrow, depth from the main channel (0–190 µm), the scale of the front positions in d and of the depth axis in f. **b**, A well before (0 h) and 1.5 h after PI addition. **c**, Time series of one well; times from polymyxin B addition. **d**, A graph of the killing-front position (distance of the PI-positive boundary from the main channel) in five independent devices (n = 36 wells each). Lines, median; shading, median absolute deviation (MAD). Arrows are the synchronised mechanical catastrophes (Fig. 2). Inset, all 180 wells (median ± MAD); dashed line, median over 120–180 h. **e**, A graph of the survival probability of the 180 wells; wells were scored as eradicated when the front reached 180 µm (Methods). **f**, Biomass velocity towards the main channel versus depth with and without polymyxin B (n = 36 wells each; mean with 95 % CI). Magenta dashed line and shading, median killing-front depth and MAD in the same 36 wells as the polymyxin B profile, marking where the velocity profile changes slope. **b** and **c** are epifluorescence images where green is GFP expressed in the bacteria and magenta is propidium iodide staining. Scale bars, 100 µm.

Biofilms were grown in Luria-Bertani broth (LB) for 60–72 h at 22 °C and then for 5 h in a defined medium (Gutnick minimal medium^55^ with 10 mM NH₄Cl and 0.4% glucose, hereafter GM10; Methods), in which the growth rate, and with it growth-driven advection, can be changed by switching the sole nitrogen or carbon source. We then supplied polymyxin B continuously (20 µg ml⁻¹; 10× planktonic minimum inhibitory concentration, MIC; Extended Data Fig. 2) together with propidium iodide (PI), a membrane-impermeant DNA dye that labels cells with compromised membranes^56^. Polymyxin B is a last-resort antibiotic^57^ and a common component of over-the-counter skin ointments, and at clinical doses it needs metabolically active cells to disrupt their membranes^58^. We found that PI diffused throughout the wells within 90 min (Fig. 1b). Sparse PI-positive cells, present before polymyxin B had acted^59^ (Extended Data Fig. 3b), served as tracers from which we calculated velocity profiles (the growth-driven velocity of the biomass at each depth in the well, Methods).

Under continuous polymyxin B exposure, biofilms expanded for at least 180 h (Fig. 1c, Supplementary Video 1). Biomass extruded into the main channel was rapidly stained by PI, but within the wells the PI-positive zone stayed shallow and stabilised after about 100 h (Fig. 1d): between 120 and 180 h the boundary sat at a median depth of 34.1 µm (median absolute deviation, MAD, 6.8 µm; n = 180 wells in 5 devices), and 169 of the 180 wells (94%) were still alive and growing at 180 h (Fig. 1e). Biomass stopped gaining velocity once it reached this boundary (Fig. 1f; Extended Data Fig. 4). In one dimension, mass conservation gives dv/dy = −g, with v the biomass velocity, y the depth from the main channel and g the local volumetric growth rate, so a velocity that no longer changes with depth means that no cells divided between the boundary and the main channel. We therefore call the boundary the killing front, and say that it advances when it moves deeper into the well and retreats when it moves back towards the main channel. Biofilms of the uropathogenic strain CFT073 also formed killing fronts, at a median position of 41.6 µm over 30–45 h, and none of 144 wells was eradicated within the first 45 h (Extended Data Fig. 5).

The killing front was transiently pushed deeper in all five devices (Fig. 1d), where this appears as a brief excursion in the otherwise flat median traces, most prominently at about 48 h. In four devices this coincided with the syringe exchange at 48 h needed to keep supply of the growth medium constant: mounting the new syringes pushed their pistons and trimmed the biomass protruding into the main channel from all wells at once, an event we term a synchronised mechanical catastrophe (Fig. 2a). Over 180 h, we detected 359 catastrophes (not only synchronised) automatically in the 180 wells (Extended Data Fig. 6a; Methods). Only 11 of them (3%) were followed by eradication within 24 h and no other well was eradicated (Extended Data Fig. 6b,c). After each catastrophe, the killing front first moved deeper into the well and then back towards the main channel (Fig. 2a,b). In 78% of the 286 catastrophes that could be followed for 40 h, it returned to within 10 µm of its pre-catastrophe depth, with a median recovery time of 8.2 h (Extended Data Fig. 6; Methods), instead of settling deeper along the nutrient gradient that trimming had shifted, as expected if a nutrient bottleneck^4^ or slow-growth tolerance^1,26^ held the front. Catastrophes transiently stopped biomass motion in the wells (Fig. 2c), which we attribute to recoil of the material after tearing (Extended Data Fig. 6d). The killing fronts advanced while motion was stopped and retreated to their pre-catastrophe depths as motion recovered (Fig. 2b,c). We therefore hypothesised that the depth of the front is set by two opposing fluxes of polymyxin B: diffusion into the well, and advection out of it with the growing biomass that binds the drug. If so, stopping biomass motion by any means, not only mechanically, should let the front advance and eradicate the biofilm.

**Fig. 2.**
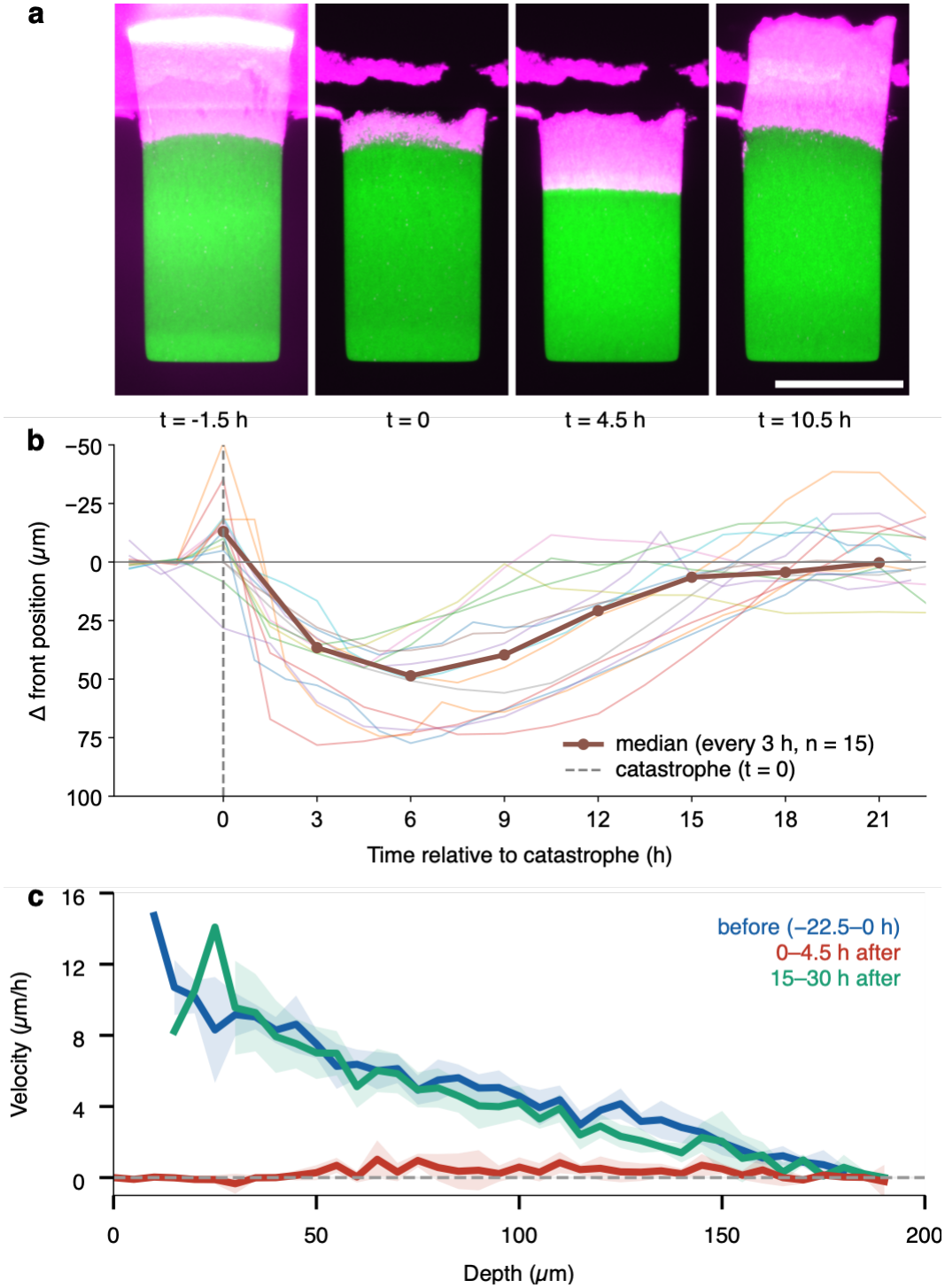
Mechanical catastrophes stall biomass motion and let the killing front advance without any change in medium. **a**, Epifluorescence images of one well 1.5 h before, at, and 4.5 h and 10.5 h after a mechanical catastrophe, with continuous dosing of polymyxin B, 20 µg ml⁻¹. Green, GFP; magenta, PI. Scale bars, 100 µm. **b**, A graph of the change in killing-front position over time relative to 1.5 h before the catastrophe, for 15 catastrophes (three wells from each of the five devices in Fig. 1d). Thin lines are individual wells, and the thick line is the median measured every 3 h; dashed line, catastrophe event (t = 0). **c**, A graph of the biomass velocity towards the main channel versus depth before (−22.5 to 0 h), 0–4.5 h after and 15–30 h after the catastrophes in **b**.

### Stopping biomass motion lets drug in

To test whether the position of the killing front depends on biomass motion, we suppressed growth-driven motion in two ways (Methods). First, after 48 h or 90 h in GM10/glucose with polymyxin B (20 µg ml⁻¹), we switched the nitrogen source from 10 mM ammonium chloride to 3 mM or 1 mM aspartic acid, respectively (Fig. 3a). Second, after growth in LB, we switched directly to GM10/rhamnose (0.4 % w/v) with polymyxin B (20 µg ml⁻¹; Fig. 3f). The nitrogen switch slowed biomass motion for the rest of the experiment, from over 8 µm h^-1^ to at most 0.4 µm h⁻¹ (Fig. 3b), whereas the rhamnose switch stopped it throughout the biofilm for over 30 h, after which growth resumed (Fig. 3g), consistent with the long growth lag after a downshift from LB^60^ to a non-preferred carbon source^61,62^. In both cases, the killing front advanced as soon as motion stopped. After the nitrogen switch, the median front reached the well bottom (scored as eradication at 180 µm; Methods) in all six devices, after 87.0 ± 16.5 h and 87.0 ± 37.5 h (median ± MAD for GM1a and GM3a wells, n = 101 and 92 wells; Fig. 3c,d; Supplementary Video 2, Extended Data Fig. 7), and by the end of imaging, about 140 h after the switch, 168 of the 193 wells (87%) had been eradicated; in the rest, the front still advanced. After the rhamnose switch, the front advanced for about 40 h while motion was arrested and during the first hours of recovery (device 1; Fig. 3g–i). Once motion had fully resumed, the front was pushed back towards the main channel, where it stabilised (Fig. 3g–i; Supplementary Video 3, Extended Data Fig. 7), and none of the 72 wells were eradicated. Switching from LB directly to GM10/glucose with polymyxin B gave the same result, the front advancing while the biomass stalled and retreating when it resumed (Supplementary Video 4).

**Fig. 3.**
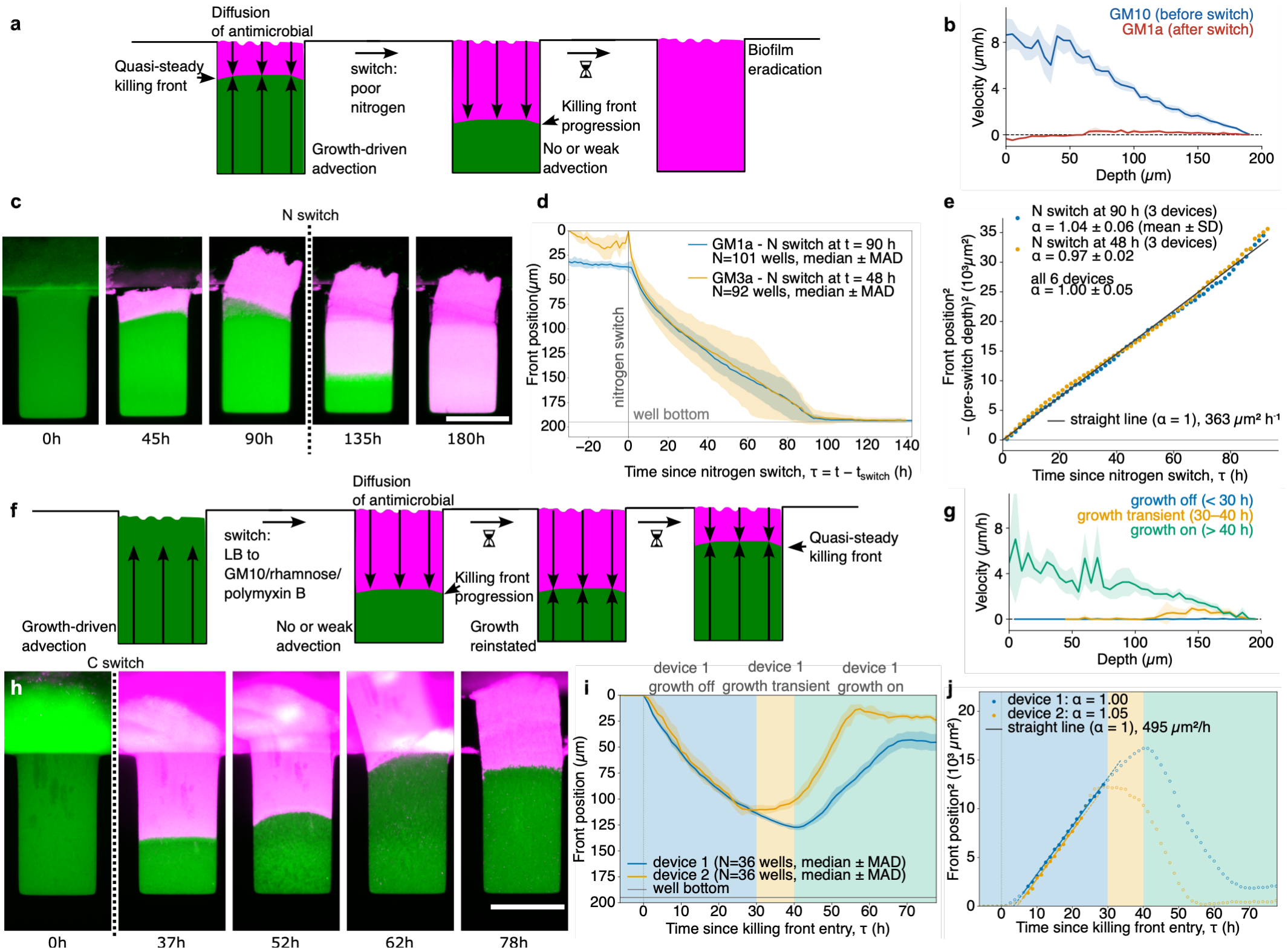
Stopping growth-driven advection makes the killing front advance as √t, resumed growth pushes it back. **a**, Nitrogen downshift: from a quasi-steady front under ammonium (GM10) and polymyxin B (continuous 20 µg ml^-1^, with PI), switching to aspartate (GM1a or GM3a) stops or weakens advection, so the front advances to eradication. **b**, Biomass velocity versus depth before (GM10) and after (GM1a) the switch in one device. **c**, One well 0–180 h after polymyxin B; dashed line, nitrogen switch at 90 h. **d**, Killing-front position versus time since the switch (τ), for switches at 48 h (to GM3a, n = 92 wells) and 90 h (to GM1a, n = 101 wells), three devices each; lines, median; shading, MAD. **e**, Squared front position (L) minus its square at the switch (L_s_), L^2^-L_s_^2^, versus τ; α, exponent of a power-law fit (mean ± s.d. of three devices per switch and of all six); solid line, α = 1 (√t front). **f**, Carbon downshift: switching from LB to GM10/rhamnose with polymyxin B stops growth during the lag, so the front advances; resumed growth pushes it back to a quasi-steady position. **g**, Biomass velocity versus depth in device 1 with growth off (τ < 30 h), resuming (30–40 h) and resumed (τ > 40 h); τ, time since the front entered the wells. **h**, One well 0–78 h after the carbon switch (dashed line). **i**, Killing-front position versus τ in two devices (n = 36 wells each; median ± MAD); shading, growth phases of device 1 from g; device 2’s front retreats earlier. **j**, L² versus τ (the front enters wells at L = 0); filled points, fitted; α and solid line as in e. Green, live biomass (a, f) or GFP (c, h); magenta, dead biomass or PI. Scale bars, 100 µm.

**Fig. 4.**
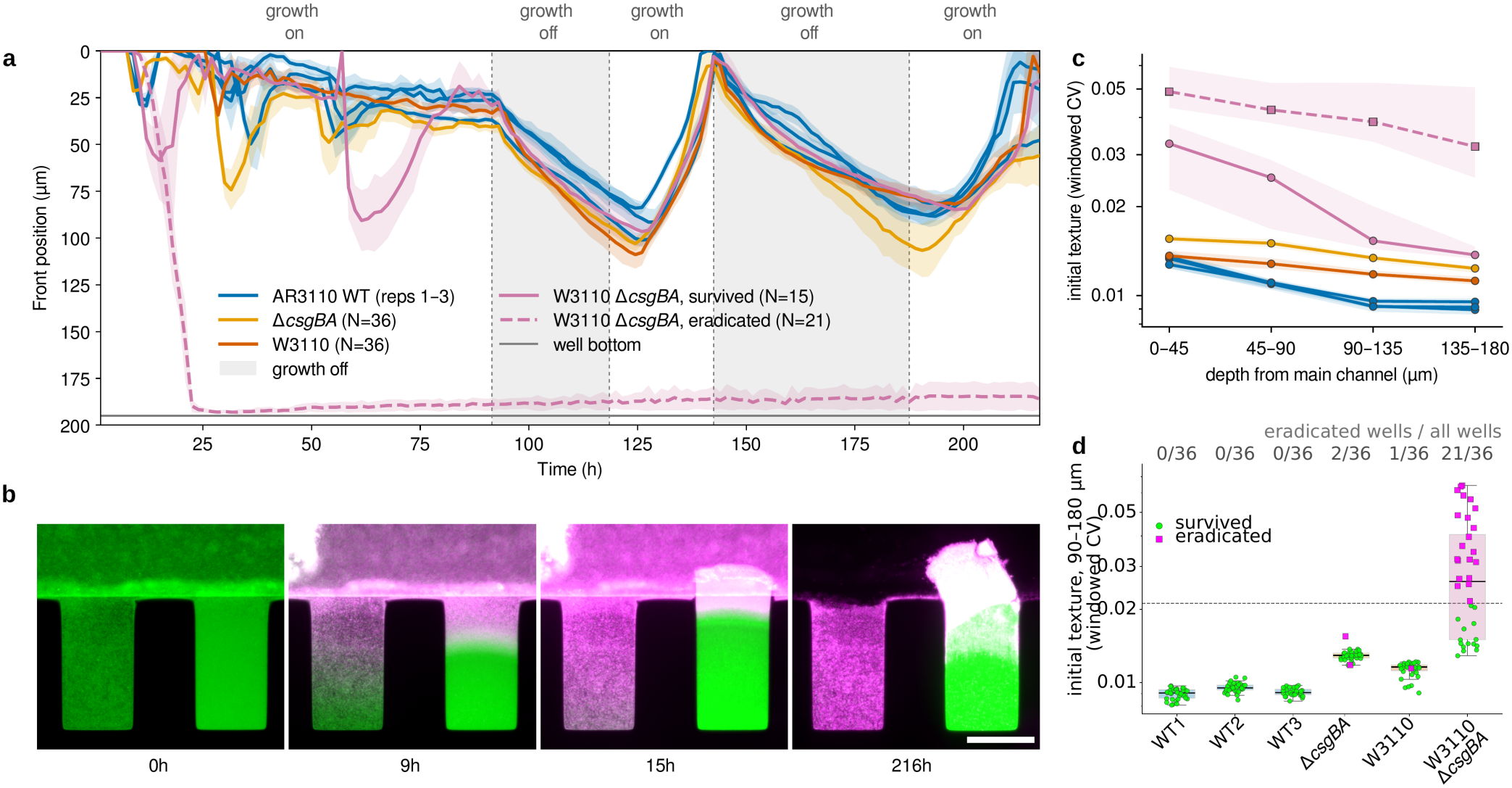
Advective ejection can be switched on and off repeatedly and requires densely packed cells. **a**, Killing-front position under continuous polymyxin B (20 µg ml⁻¹) and PI while the sole nitrogen source alternated between ammonium chloride 10 mM (growth on) and aspartic acid 1 mM (growth off; grey), for AR3110 WT (three devices), AR3110 ΔcsgBA, W3110 and W3110 ΔcsgBA (one device each; n = 36 wells per device). W3110 ΔcsgBA wells are plotted by outcome: surviving (n = 15; solid) and eradicated (n = 21; dashed). Lines, median; shading, MAD. **b**, Epifluorescence images of two neighbouring W3110 ΔcsgBA wells, loosely (left) and densely (right) packed, 0 to 216 h after polymyxin B addition. Green, GFP; magenta, PI. **c**, Texture of GFP fluorescence at polymyxin B addition (coefficient of variation within a 10 µm window, high when bright cells are separated by dark gaps; Methods) in four depth bands, per wild-type device and mutant, with W3110 ΔcsgBA wells by outcome; colours and line styles as in a. Lines, median; bands, interquartile range. **d**, Texture of the deeper part of each well (90–180 µm from the main channel). Points, individual wells (green circles, survived; magenta squares, eradicated); boxes, median and interquartile range; whiskers, full range; numbers above, eradicated wells out of all wells over the 216 h. Dashed line, initial texture above which every W3110 ΔcsgBA well was eradicated (0.0211). Every eradicated W3110 ΔcsgBA well was eradicated 9–16.5 h after the killing front entered it (19.5–28.5 h after polymyxin B addition), and the three eradicated wells of the other strains much later (37.5, 126 and 193.5 h).

We then asked whether deep cells need a higher concentration of polymyxin B to die, i.e. if the MIC of polymyxin B in our wells depends on a given cell’s depth in the well. Assuming no biomass motion after nutrient switches (Fig. 3b,g), drug spreads from the main channel (a continuous drug source) into wells by diffusion only. If the MIC is independent of the well depth, then the killing front should advance with the square root of time^63^ (ref. 63, §13.1 for a boundary at which arriving drug is immobilised, and section 3.3.2 for a fixed concentration level in a non-reacting medium), so its squared depth should grow linearly with time; depth-dependent MIC should lead to a non-linear advance of squared front position in time as e.g. deeply positioned cells would have higher MIC than cells close to the main channel. The squared killing front position advanced linearly in time after both metabolic switches (Fig. 3e,j). Fits of L^2^ − L_s_^2^ ∝ τ^α^ (L, front depth; L_s_, front depth at the switch; τ, time since the nitrogen switch, or since the front entered the wells after the carbon switch; α = 1 for exact linearity) gave α = 1.00 ± 0.05 for the nitrogen switch (mean ± s.d. of 6 devices; n = 193 wells) and α = 1.00 and 1.05 for the two carbon-switch devices (n = 72 wells), with a mean R² of 0.997 for straight-line fits after both switches (Methods; Extended Data Fig. 7b). The front thus moved as a diffusing concentration front. A lethal concentration that rose with depth would make the squared front position advance sublinearly, so α = 1.00 ± 0.05 bounds any systematic increase in the local lethal concentration of polymyxin B with depth to about a factor of two to three, rather than excluding it (Supplementary Note 1). Deep cells are in any case metabolically competent: they take up kanamycin, whose uptake requires respiration, and die (Fig. 5c), and polymyxin B delivered from the well bottom kills them while the biofilm keeps growing (Fig. 6). Loss of energy-dependent adaptation, proposed for colistin (polymyxin E) and chlorhexidine in *Pseudomonas aeruginosa* biofilms^29–31^, would also predict killing after growth slowed, but not the advance of the front when motion stalled after mechanical catastrophes in unchanged medium (Fig. 2). Because stalling biomass motion mechanically had the same effect on the front as the metabolic switches, polymyxin B penetration in these biofilms is coupled to growth-driven biomass motion.

**Fig. 5.**
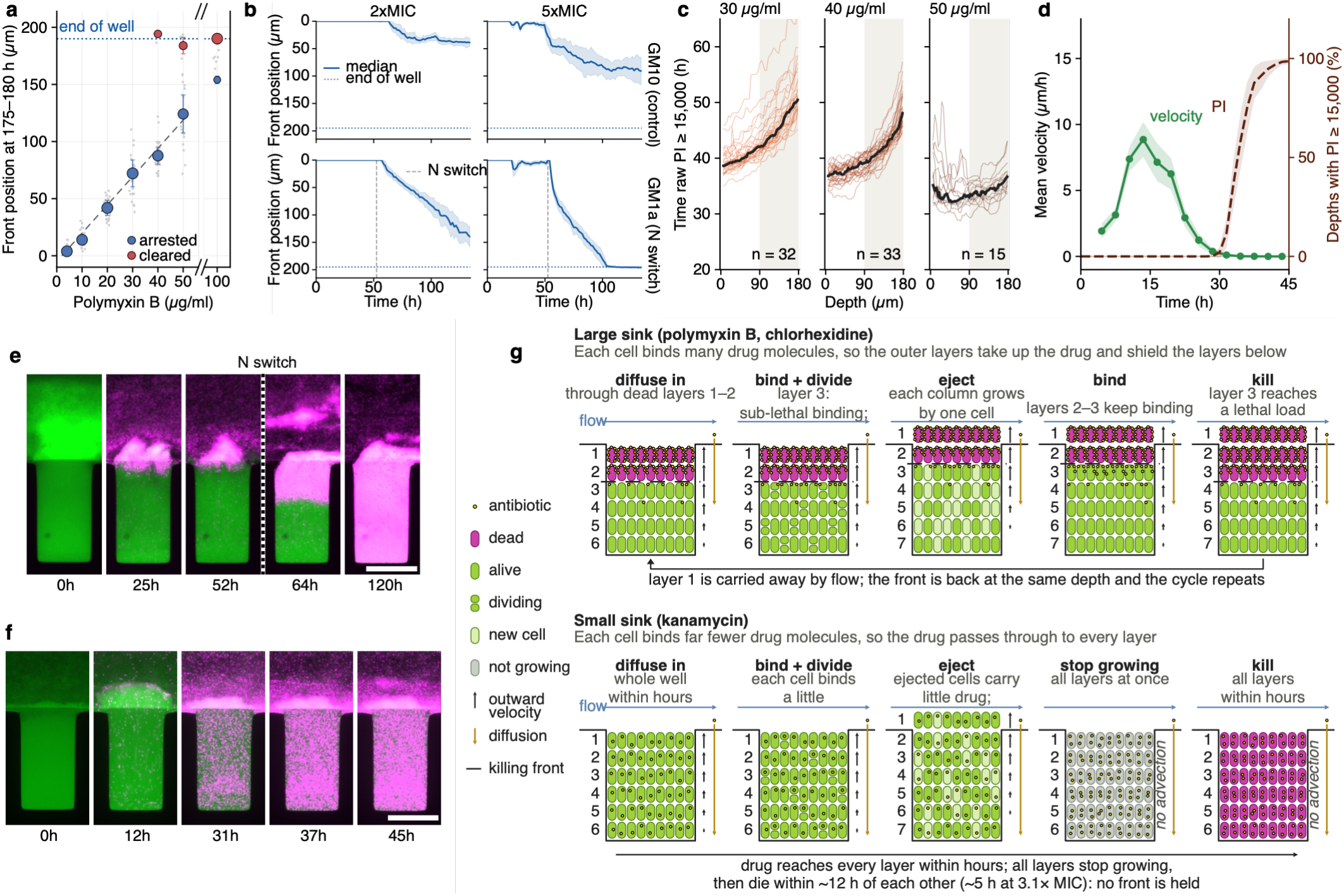
Killing fronts scale with dose and require a large cellular sink. **a**, Killing-front position at 175– 180 h versus polymyxin B dose. Large markers, median ± MAD of arrested (blue) and cleared (red; front beyond 165 µm) wells at each dose, sized by number of wells; grey dots, individual wells; dashed line, linear fit with zero front position at the planktonic MIC (2 µg ml⁻¹; Methods); dotted line, end of well; n = 33–36 wells per dose. **b**, Killing-front position under chlorhexidine at 2× and 5× planktonic MIC, without (top) and with (bottom) a nitrogen switch (dashed line). Lines, median; shading, MAD. **c**, Time at which PI first reached fluorescence of 15,000 a.u. versus depth at 30, 40 and 50 µg ml⁻¹ kanamycin (n = 32, 33 and 15 wells that kept their biomass near the main channel; Methods; Extended Data Fig. 9c). Thin lines, individual wells; thick line, median; grey band, deep half of the well (90–180 µm). **d**, Mean biomass velocity (solid green; 24 tracked wells, 3 h bin) and percentage of depths with PI ≥ 15,000 a.u. (dashed brown; the 15 wells of c) over the whole well (0–180 µm) at 50 µg ml⁻¹ kanamycin over time. Mean ± 95% CI. **e**,**f**, One well under 5× MIC chlorhexidine (**e**; dashed line, nitrogen switch) and 50 µg ml⁻¹ kanamycin (**f**). Scale bars, 100 µm. **g**, Model of a large (top; polymyxin B, chlorhexidine) and a small (bottom; kanamycin) cellular sink.

**Fig. 6.**
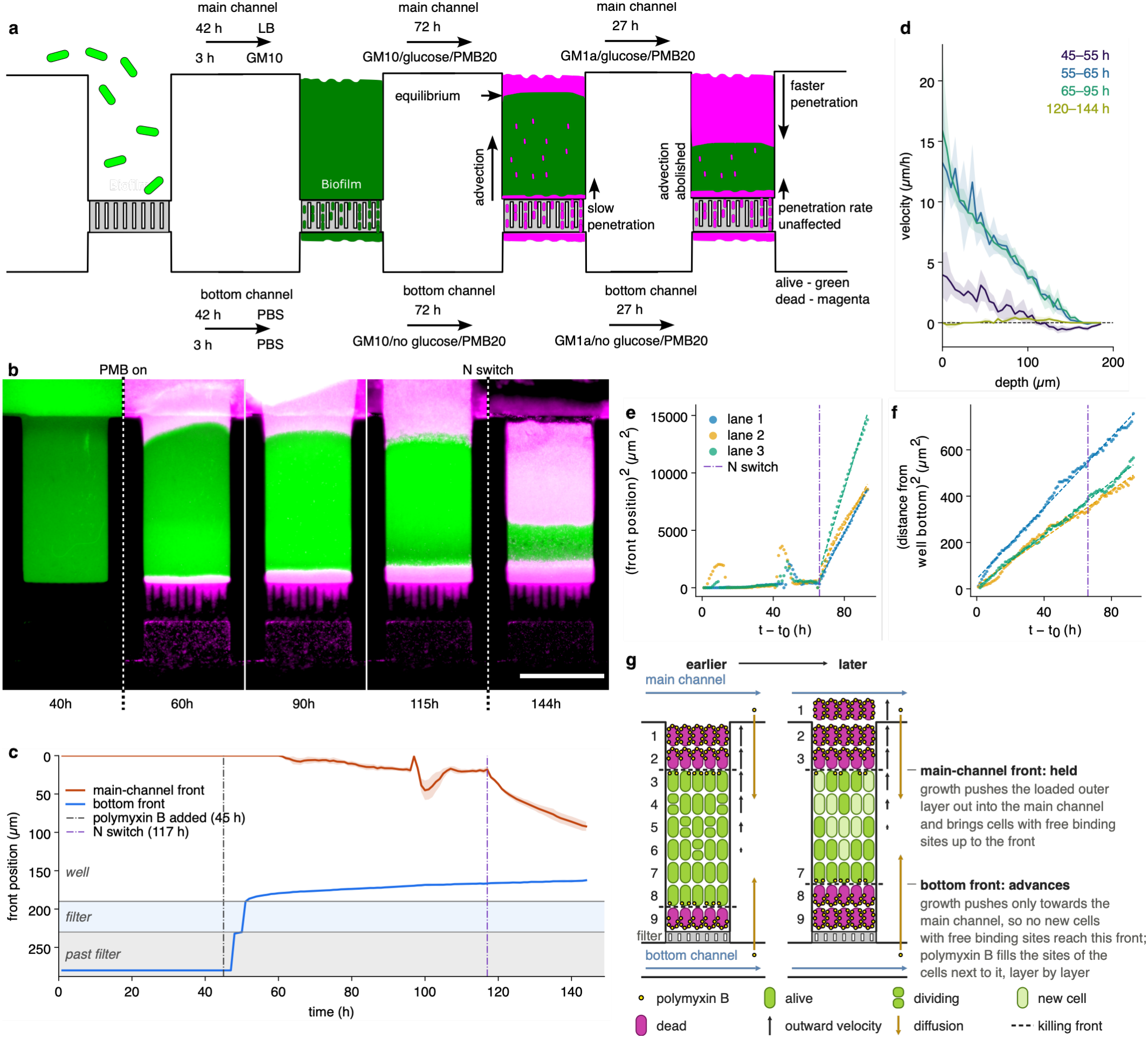
Delivering polymyxin B from the well bottom bypasses advective ejection. **a**, Filter device and timeline (times from the start of LB flow). Each well opens into the main channel and, through a filter (<1 µm high; Methods), into the bottom channel. From 45 h, both channels carried polymyxin B (20 µg ml⁻¹; PMB20 in a) and PI in GM10, with glucose only in the main channel (all other nutrients in both), so growth pushed biomass towards the main channel; at 117 h, switching both to aspartic acid (GM1a) stopped growth. **b**, One well at 40 h (before polymyxin B), 60, 90 and 115 h (before the nitrogen switch) and 144 h (after it). Green, GFP; magenta, PI. Scale bars, 100 µm. **c**, Position of the main-channel front (orange) and the bottom front (blue) in lane 1 (n = 36 wells; lines, median; shading, MAD); bands, filter and past filter; dash-dotted lines, polymyxin B addition and nitrogen switch. **d**, Biomass velocity (positive towards the main channel) versus depth in four time windows in lane 1; mean ± 95% confidence interval. **e**, Squared position of the main-channel front versus time since the bottom front reached the well bottom (t − t₀; t₀ = 51 h) in three lanes; points, medians of 36 wells; dashed lines, straight-line fits after the switch (dash-dotted line). **f**, Squared distance of the bottom front from the well bottom versus t − t₀ (colours as in e); dashed lines, fits over the whole record. **g**, Model (symbols as in Fig. 5g): growth moves biomass only towards the main channel, so the main-channel front is held by cells with free binding sites brought up from below, whereas the cells next to the bottom front are not replaced and polymyxin B fills their sites layer by layer.

### Packed cells carry polymyxin B

The coupling of polymyxin B transport to biomass motion implies that the drug is held by a moving component of the biofilm, either the extracellular matrix or the cells themselves. To identify the carrier, we used the same strain as before (AR3110, producing curli and cellulose, which we call wild type or WT here), and strains lacking curli, cellulose, or both: AR3110 Δ*csgBA* (no curli), the parent strain W3110 (no cellulose; AR3110 is W3110 with the *bcsQ* codon repaired^53^) and W3110 Δ*csgBA* (no cellulose, no curli).

In the same experiment, we switched biomass motion on and off by alternating the sole nitrogen source between ammonium chloride and aspartic acid (Fig. 4a). In AR3110 WT (3 devices, n = 108 wells), the curli knockout (AR3110 Δ*csgBA*, 1 device, n = 36 wells) and the cellulose knockout (W3110, n = 36 wells), the killing front advanced each time motion stopped and retreated each time growth resumed, and only 3 of the 180 wells were eradicated over 216 h, two after mechanical catastrophes and one late in the experiment (Fig. 4a,d). Advective ejection is therefore reversible and controllable, and requires neither curli nor cellulose individually.

The double mutant (W3110 Δ*csgBA*) split into two populations: 21 of 36 wells were eradicated 12.1 ± 2.0 h (mean ± s.d.) after the killing front entered the well, whereas the other 15 survived the full 216 h with the same front cycling as the other strains (Fig. 4a,b; Supplementary Video 5). Ejection can thus proceed without either polymer, which rules them out as the sole carriers of polymyxin B. We hypothesised that the eradicated wells were too loosely packed to sustain ejection^8^. To test this, we measured the packing of W3110 Δ*csgBA* cells just before polymyxin B dosing as the texture of GFP fluorescence, which increases as packing loosens (Methods; Extended Data Fig. 8). Surviving double-mutant biofilms were loosely packed near the main channel but densely packed deeper in the well, whereas eradicated ones were loosely packed throughout (Fig. 4c); in the deep region, 90–180 µm from the main channel, texture was lower in every surviving double-mutant biofilm than in any eradicated one (Fig. 4d). Dense cell packing is therefore required for advective ejection, and curli or cellulose make it more likely that a biofilm reaches it. Polymyxin B also binds DNA^64^, but extracellular DNA staining was near background in these biofilms (Extended Data Fig. 3c), suggesting limited binding. We therefore propose that polymyxin B is bound and carried by the densely packed cells themselves.

### Ejection needs a large cellular sink

Biomass motion can hold the killing front in place (Figs 1-4). We reasoned that the front settles where the diffusive supply of drug from the main channel through the dead biomass matches its removal at the killing front, to which growth keeps delivering cells with free binding sites, like a conveyor belt (Fig. 5g). If dead cells take up no further drug, it diffuses through them along a linear gradient, so the supply falls as the front deepens, and the front settles at the position *L* where supply matches the rate *F* at which the front removes drug: *L* ∝ (*c*_0_ − *c*\*)/*F*, where *c*_0_ is the drug concentration in the main channel and *c*\* the lethal concentration at which cells become PI-positive^63^ (Supplementary Note 1). If the dead biomass instead kept binding drug, part of it would be bound before reaching the front, and steady state *L* would not scale linearly with dose (Supplementary Note 1). Where cells bind a drug at low capacity, the drug should penetrate the biofilm rapidly and reach the well bottom despite cell growth^5^ (Supplementary Note 1).

Polymyxin B fronts followed the linear law. Across 2–25× planktonic MIC (4–50 µg ml⁻¹), the front position at 175–180 h increased linearly with dose (Fig. 5a). A further dose of 100 µg ml⁻¹ (50× planktonic MIC) was measured but held out of the fit, because most wells at that dose were cleared rather than arrested. Least-squares fits to the medians of the arrested (steady-state) wells, with c* between the planktonic MIC and the lowest tested dose (2–4 µg ml⁻¹), gave R² = 0.99 for the linear law, against 0.91–0.95 for the square-root scaling and 0.73–0.85 for the logarithmic scaling (Supplementary Note 1; Methods). The slope (2.47 µm per µg ml⁻¹, with *c*\* at the planktonic MIC) places the steady state killing front at the well bottom (190 µm) at about 80 µg ml⁻¹; no well was cleared (Methods) at 4–30 µg ml⁻¹, whereas 17%, 25% and 91% were at 40, 50 and 100 µg ml⁻¹. The approximately linear dependence of steady state killing-front position on polymyxin B concentration is consistent with a large cellular binding capacity in the dead zone, with effective drug removal occurring predominantly at the killing front (Supplementary Note 1).

To test the prediction for cells binding drugs at low capacity, we compared chlorhexidine and kanamycin. Chlorhexidine, like polymyxin B, binds lipopolysaccharide (LPS) and disrupts the cell membrane^65^; with about 10^6^ LPS molecules per cell^66^, cells should be a large sink for both. Kanamycin, an aminoglycoside, binds ribosomes at high affinity. Dihydrostreptomycin, another aminoglycoside, binds ribosomes one molecule to one ribosome^67^. Slowly growing bacteria such as ours contain fewer than 10⁴ ribosomes per cell^68^. Aminoglycosides also associate with lipopolysaccharide during self-promoted uptake, so we treat our cells as a far smaller or lower-affinity sink for kanamycin than for chlorhexidine, rather than one set by ribosome number alone. Kanamycin kills slowly, hours after energy-dependent uptake^69^, so we hypothesised it could diffuse into the wells completely before eradicating the biofilms.

Chlorhexidine behaved like polymyxin B (Fig. 5b,e; Supplementary Video 6): at 2× and 5× planktonic MIC (about 2 and 5 µg ml⁻¹, respectively), fronts reached steady positions that increased with dose, and stopping biomass motion with a nitrogen switch at about 50 h released them towards the well bottom. Kanamycin (planktonic MIC 16 µg ml⁻¹) formed no steady-state front: at 30, 40 and 50 µg ml⁻¹ (1.9×, 2.5× and 3.1× MIC), PI staining reached the bottom of all 36 wells at each dose (Fig. 5c,f), although wells that had lost biomass near the main channel were excluded from the depth-resolved timing (Extended Data Fig. 9c,Methods), whereas polymyxin B at 2× MIC was held within a few micrometres of the main channel (Fig. 5a). At the maximum kanamycin dose the whole well died at roughly the same time: the median time at which a depth became PI-positive ran from 32.1 h at 50 µm to 36.7 h at 178 µm, so 4.6 h separated the first depth to die from the last, against 11.8 h and 11.3 h at 30 and 40 µg ml⁻¹ (Fig. 5c; Supplementary Video 7), and the first depth to die was 50 µm rather than the well opening, so over the whole well the deaths were not ordered inward (two-sided sign test on the per-well slope, p = 0.61; Extended Data Fig. 9a). A weak inward ordering did remain over the deeper half of the well (+3.0 h per 100 µm, p = 0.007; Extended Data Fig. 9b), but at that rate a front would cross the well in about five hours, whereas the polymyxin B front held its position for days. At 50 µg ml⁻¹ kanamycin, biomass motion stopped by about 30 h (Fig. 5d) despite no changes to the media in that period; we therefore assume kanamycin reached the well bottom in this time and caused cells to stop growing. Thus, kanamycin reached the bottom layers while the biofilms were growing, and advective ejection did not protect them. Death followed once motion had stopped: at 50 µg ml⁻¹ kanamycin, when mean biomass velocity first became indistinguishable from zero at 31.5 h, 11.8% of depths were PI-positive (2% before that), and 90% of well depths were PI-positive at 39 h (Fig. 5d; Extended Data Fig. 9). All three drugs are polycations, which are thought to be held back in biofilms by the anionic matrix^32^, yet only the two that cells bind in large amounts were held in the outer layers (Fig. 5g).

### Delivery from below bypasses ejection

Because advective ejection relies on cells carrying the bound antimicrobial towards the main channel, we hypothesised that it acts only against antimicrobials entering from the main channel and could be bypassed by supplying the antimicrobial from the well bottom. To test this, we designed a device in which each well was connected to two channels: the main channel, as before, and a bottom channel joined to the well bottom through a filter less than 1 µm high that retained most of the biomass in the well (Fig. 6a; Extended Data Fig. 1b,c). Although some cells passed the filter, biomass in the wells still flowed towards the main channel (Fig. 6d). After biofilm establishment, polymyxin B (10× planktonic MIC) and PI were supplied through both channels, with glucose only through the main channel, so that biomass was pushed only towards the main channel (Fig. 6a,d; Methods). The killing front entering from the main channel (the main-channel front) stabilised close to the main channel, as in the single-channel device (Fig. 1), whereas cells in and beyond the filter were rapidly killed (Fig. 6b,c). The front entering through the filter (the bottom front) advanced towards the main channel, killing the bottom layers that the main-channel front never reached (Fig. 6b,c; Supplementary Video 8). The squared distance of the bottom front from the well bottom grew linearly with time (Fig. 6f; R² = 0.98–0.995 in three lanes), as expected for polymyxin B diffusing into motionless biomass (Fig. 3), whereas the main-channel front held a constant depth (Fig. 6c,e). Delivering polymyxin B from the bottom thus bypassed advective ejection. We then stopped biomass motion at 117 h by switching the nitrogen source in both channels from 10 mM ammonium chloride to 1 mM aspartic acid, as in Fig. 3. The main-channel front then advanced by diffusion, its squared depth growing linearly with time (Fig. 6e; R² = 0.98–0.998), as in single-channel wells after the same switch (Fig. 3), whereas the bottom front was unaffected: the slope of its squared distance was 4.4 µm² h⁻¹ in the 12 h before the switch and 5.5 µm² h⁻¹ in the 12 h after it, against 1 and 378 µm² h⁻¹ for the main-channel front, respectively (medians of 108 wells; Fig. 6f; Extended Data Fig. 10c). The bottom front advanced more slowly than the main-channel front after the nitrogen switch, in part because the filter restricts the supply: its total cross section (ten channels, each 5 µm wide and under 1 µm high) is at least twenty times smaller than that of the well opening (100 × 10 µm). Thus, less polymyxin B per unit time arrives at the well bottom than at the well main channel opening (Extended Data Fig. 1b,c). That ratio alone would place the slope of the squared bottom-front distance near 20 µm² h⁻¹ rather than the 4.4 µm² h⁻¹ measured; the remainder is consistent with the further resistance of the immobile, drug-saturated biomass filling the 50 µm-long filter channels and the smaller well below them, which polymyxin B must cross before reaching the biomass in the well itself (Methods). The behaviour of the main channel and bottom killing fronts shows that advective ejection depends on the direction of drug delivery relative to the biomass flow (Fig. 6g).

## Discussion

Growth-driven advection has been neglected as a way of clearing antimicrobials from biomass, because it is much slower than diffusion^2,9,10^. That comparison holds for freely diffusing molecules. We find that it fails when the antimicrobial binds the actively growing cells. Binding slows the net inward diffusion of the drug enough for growth-driven advection to match it. For polymyxin B and chlorhexidine, our results indicate that the growing biomass acts as a moving sink: cells take up the antimicrobial at the killing front and carry it outwards, while growth brings up cells with free binding sites from below. Irreversible sorption was proposed to explain reduced biofilm susceptibility, though sorption on the required scale had not then been demonstrated^5^. A static biofilm that irreversibly binds drug would delay penetration, consistent with our observations that once biomass motion stopped, the killing front reached the well bottom after a median 87 h (Fig. 3d). We add that sorption to a biomass that keeps moving turns that finite delay into a steady state, holding a quasi-steady front that lets a biofilm survive more than a week of continuous exposure.

Two opposing fluxes therefore set the depth of the killing front: free antimicrobial diffusing inwards through the dead biomass, and binding sites delivered to the front by growth. If the dead biomass takes up no further drug, the front settles where diffusive supply matches removal at the front (Fig. 5a). When growth stops, the antimicrobial fills the remaining sites and the front advances with the square root of time (Figs 3 and 6).

Advective ejection therefore requires a large cellular sink and densely packed cells (Fig. 4). A cell binds on the order of 10^6^ polymyxin B molecules but carries fewer than 10^4^ ribosomes, the high-affinity target of kanamycin (Supplementary Note 1). We found that when biofilms were treated with polymyxin B or chlorhexidine, a stable killing front formed at a dose-dependent depth, whereas during kanamycin exposure, kanamycin reached the bottom of every well (Fig. 5c,d). All three antimicrobials are cationic, so charge alone does not decide advective ejection.

Our results argue against the usual explanations for biofilm recalcitrance. Slow-growth tolerance^1,26^ and persistence^70^ predict that protection rises as growth slows, yet stopping biomass motion advanced the killing front and restarting it pushed the front back (Figs 2–4). The deep cells were not dormant: biomass velocity rose from the well bottom towards the killing front, which requires growth below it (Fig. 1f). These cells took up kanamycin, whose uptake requires respiring cells, and died (Fig. 5c). Nor was the front set by a nutrient gradient^4^: after mechanical catastrophes removed the outer biomass, the front returned to its previous depth rather than settling deeper (Fig. 2). Nutrient limitation also acts in the opposite direction, since faster growth kills more where nutrient supply limits killing, whereas here faster growth kills less, even though both antimicrobials require active metabolism. Polymyxin B delivered from the well bottom killed the deeply positioned cells while the biofilm kept growing (Fig. 6), so protection was set by the transport path, not by the state of the cells.

Our study has limitations: the wells were quasi-two-dimensional; we used two *E. coli* backgrounds (W3110 and its derivative AR3110, and the uropathogenic strain CFT073), grown at 22 °C; we inferred the size of the sink rather than imaging bound antimicrobial; both ejected antimicrobials act on membranes.

Our measurements also constrain the effective diffusivity of free polymyxin B in the dead biomass and the binding capacity of that biomass only in combination, not separately. With the capacity estimated at about 1 mg ml⁻¹ (Supplementary Note 1) and a diffusivity a third of the aqueous value, the killing front would reach the well bottom about 3 h after biomass motion stopped, rather than the 87 h measured (Fig. 3d). Closing that thirtyfold gap requires the effective diffusivity in saturated dead biomass to be of the order of 1% of the aqueous value, or the capacity to be some thirtyfold larger than estimated, or binding behind the front to be a reversible partition rather than irreversible filling.

We predict that advective ejection operates wherever a binding molecule enters a biomass from the side towards which biomass expands, as in hair follicles^19^, tonsillar crypts^21,22^ and periodontal pockets^23^. It was suggested that some surgical site infections may result from bacteria in skin pores not being eradicated by chlorhexidine applied to decolonise the patient’s skin before surgery, consistent with release from follicles cut by a knife^71^. Our results suggest that advective ejection in skin pore bacterial populations might help prevent chlorhexidine-based eradication. In our biofilm system, chlorhexidine at 5× MIC killed to a median depth of 85 µm within 10 h once growth stopped and eventually eradicated all 36 wells; growing biofilms took 39 h longer to reach 85 µm and held the front there (Fig. 5b). Antisepsis leaves chlorhexidine on the skin at concentrations from below 20 to above 1,000 µg ml⁻¹ ^72,73^. Clearance of follicular bacteria should then depend on whether residual chlorhexidine penetrates faster than sebum-fed growth ejects it. Increased contact time of a skin pore to chlorhexidine source should increase chances of eradication of follicular bacteria and potentially reduce chances of surgical site infections.

Because protection is directional, delivery from the base of a colonised surface or cavity, such as antimicrobials released from a catheter or implant surface or drugs reaching a follicle from the surrounding tissue, could reach cells that topical application cannot. Beyond bacteria, many anticancer drugs bind cells and penetrate tumours poorly^74^, and untreated glioblastomas expand radially at a median of 29.6 mm per year^75^, about 3.4 µm h⁻¹, within the range of biomass velocities in our wells (Fig. 3b); whether growth-driven cell flow adds to poor drug penetration in tumours remains to be tested. Binding to cells is general across living systems, so growth-driven advection should not be disregarded as a transport mechanism in growing biomass.

## Acknowledgements

We thank S. Datta and T. Dhar for discussions; and F. Seichepine and S. Forouzanfar for technical help.

## Methods

### Bacterial strains

*E. coli* AR3110 was obtained from the laboratory of Kevin Foster, Oxford University, UK. *E. coli* W3110 was obtained from the laboratory of Harry Low, Imperial College London, UK. *E.* coli CFT073 was obtained from ATCC (number 700928). *csgBA* deletion mutants were constructed by λ-Red recombineering. Linear constructs were assembled by overlap-extension (“stitch”) PCR, joining ∼500 bp regions flanking the *csgBA* locus to a kanamycin resistance cassette using Phusion polymerase; products were gel-verified, purified, and pooled to >1 µg. Recipient cells carrying pKD46 were grown at 30 °C in LB + 100 µg/ml ampicillin, induced with 1 mM L-arabinose for 30 min to OD600 ≈ 0.6-0.7, and made electrocompetent by two ice-cold washes in 15% (v/v) glycerol. Cells were electroporated with 1-5 µg of the construct, recovered in SOC for 2 h at 37 °C, and plated on LB + 50 µg/ml kanamycin. Transformants were patched at 42 °C to cure pKD46 and screened by colony PCR with a flanking primer paired with a kanamycin cassette-internal primer. Deletions were confirmed by Sanger sequencing of the locus amplified from chromosomal DNA. The cassette was then excised with pCP20 by growth at 37 °C then 44 °C, and loss of both the cassette and helper plasmid confirmed by replica patching and colony PCR.

AR3110 and W3110 WT and Δ*csgBA* mutants were transformed with constitutively expressed sfGFP for fluorescence imaging (AR3110 *Pmax:sfgfp*::Tn7). A *sfgfp* expression cassette was inserted at the *att*Tn7 site downstream of *glmS* using the Tn7 delivery vector pGRG25^1^. pGRG25 was electroporated into the recipient strain with recovery and selection at 30 °C on LB + 100 µg/ml ampicillin. Single transformants were grown overnight at 30 °C in LB containing 0.5% (w/v) L-arabinose without ampicillin to induce transposase expression, then streaked on LB + 0.5% arabinose and incubated at 42 °C to cure the plasmid, followed by a second non-selective streak at 42 °C. Fluorescent colonies were screened for ampicillin sensitivity to confirm plasmid loss.

### Media and antimicrobials

Biofilms were established in Luria-Bertani broth (LB, Miller) for 60–72 h at 22 °C, long enough for them to fill the wells and produce curli^2^, and were then moved to Gutnick defined medium^3^ (per litre 4.7 g KH₂PO₄, 13.5 g K₂HPO₄, 1.0 g K₂SO₄ and 0.1 g MgSO₄·7H₂O, with Ho-LE trace elements at 1:1,000). Gutnick medium has a single carbon source (0.4% (w/v) glucose or rhamnose) and a single nitrogen source (10 mM NH₄Cl, growth-permissive, GM10; or 1 or 3 mM aspartic acid, growth-limiting, GM1a and GM3a), so the growth rate could be changed in a controlled way. Biofilms were kept in GM10/glucose for 5 h before any antimicrobial was added, because the switch from LB caused a lag phase (Supplementary Video 4); the much longer lag after a direct switch to GM10/rhamnose was used to stop biomass motion in the carbon-switch experiment (Fig. 3f–j). Polymyxin B (sulphate form, Sigma-Aldrich, P1004), chlorhexidine gluconate (chlorhexidine digluconate, Sigma-Aldrich C9394; 20% (w/v) in H₂O), kanamycin (sulfate, Scientific Laboratory Supplies, K1377) and propidium iodide (PI, 3 µM throughout; Invitrogen P1304MP) were added from stock solutions. MICs were determined by broth microdilution (two-fold dilutions, OD_600_ read after 24 h at 37 °C) in GM10 (Extended Data Fig. 2). The polymyxin B MIC for AR3110 was 2 µg ml⁻¹ in GM10, and no colonies were recovered at or above it. The media, doses, switch times and frame intervals of every experiment are listed in Supplementary Table 1.

### Microfluidic devices

Two device variants were used (Extended Data Fig. 1). The base chip (all experiments except Fig. 6) had six independent channels, each a main channel 400 µm wide, about 10.5 mm long and 44 µm high, lined by 36 dead-end wells 190 µm long, 100 µm wide and 10 µm high (36 shorter wells, 145 µm long, were not analysed). The 10 µm well height fits only ca. 10 layers of cells, which allows quantitative epifluorescence imaging and keeps most cells in contact with other cells rather than with the PDMS or glass. The taller main channel carries the flow at low hydraulic resistance, and the flow trims the biomass extruded from the wells. The filter chip (Fig. 6) had three independent systems. Each had a main and a bottom channel (both 400 µm wide, 40 µm high) and 36 wells of the same size. The bottom of each well connected to a smaller well (50 × 100 × 10 µm) opening into the bottom channel, through a filter of ten channels 50 µm long, 5 µm wide and less than 1 µm high. Moulds were made in SU-8 by maskless photolithography (Smart Print UV, Microlight 3D; two layers for the base chip, three for the filter chip). Devices were cast in PDMS (Sylgard 184, Dow, USA) (1:10 curing agent:base w/w), punched (1 mm punchers, Kai Medical, Japan) and bonded to 1 mm glass slides after oxygen plasma treatment (Harrick Plasma, USA).

#### Device operation

Experiments ran at 22 °C. Devices were connected through PTFE tubing (Bola Bohlender, Germany, 0.5 mm inner diameter) and 25G needles (Terumo Agani, Japan) to 20 ml syringes (Terumo Agani, Japan) in syringe pumps (NE-4000 or NE-1600, New Era Pump Systems, USA). Each device was flushed with 70% ethanol for 15 min, then LB, then inoculated with a dense overnight culture (LB, 37 °C, 225 rpm). It was then perfused with LB at 270 µl h⁻¹ for 60–72 h. Media were changed by exchanging syringes. Mounting a new syringe could push the piston and cause synchronised mechanical catastrophes across a device (Figs 1 and 2). Antimicrobials prevented overgrowth of the main channel over more than 200 h of perfusion. In the filter chip, the bottom channel received PBS (470 µl h⁻¹) during establishment, and from the antimicrobial step onwards the same media as the main channel but without glucose. Glucose therefore reached the wells only from the main channel, so growth pushed biomass only towards it. Cells that crossed the filter during establishment found no nutrients in the bottom channel and stopped moving.

### Imaging

Images were acquired on two Leica DMi8 epifluorescence microscopes with automated stages, K5 cameras and 20× objectives (NA 0.4; 0.325 µm per pixel), with GFP (excitation/emission 450– 490/500–550 nm or 460–500/512–542 nm) and PI (541–551/565–605 nm or 540–580/592–668 nm) filter sets, at the frame intervals listed in Supplementary Table 1. Settings and hardware were fixed within each experiment, autofocus was not used, and the room was kept at 22 °C by air conditioning.

### Killing-front tracking

Each well was rotated and cropped in Fiji software with the well opening at *y* = 0, the crop placed by eye so that the vertical midline of the cropped image ran down the well clear of any immobile dead biomass attached to a side wall, most commonly in the well middle section. The PI intensity was read along that midline, a 1-pixel-wide vertical line, from the opening to beyond the well bottom (0.325 µm per point) in every frame. The killing front was defined by a fixed PI threshold, identical for all wells of a run and well above the signal of live biofilm, rather than by a fraction of the maximum, because the maximum PI signal changes with the biomass in the main channel and with mechanical catastrophes. The front in a frame was the deep end of the deepest contiguous run of points at or above the threshold that was at least 5 µm long, or that started within 1 µm of the opening whatever its length, without smoothing or gap bridging; a frame without such a run had a front at 0 µm. Isolated dead cells or debris deeper in the well, and immobile dead biomass on the side walls, were therefore not read as the front. The thresholds were 7,000 a.u. under continuous polymyxin B (Figs 1 and 2), 20,000 and 7,000 a.u. for the nitrogen switches at 90 and 48 h and 3,000 a.u. for the carbon switch (Fig. 3), 30,000 a.u. for nitrogen cycling (Fig. 4), 10,000 a.u. for the polymyxin B dose series (7,000 a.u. at 20 µg ml⁻¹; Fig. 5a), 500 a.u. for chlorhexidine (Fig. 5b), 26,000 a.u. for the filter chip (Fig. 6) and 300 a.u. for CFT073, whose PI signal was about 50 times lower (Extended Data Fig. 5). The effect of the threshold on the front position is shown in Extended Data Fig. 3d. In every experiment a well was scored as eradicated when its front reached 180 µm: the well bottom lay at a different depth in each cropped image, and the fronts of fully killed wells stopped between about 185 and 200 µm. CFT073 wells whose biofilm had been blown out during syringe handling (36 of 180) were excluded (90th-percentile PI over 0–15 µm below 600 a.u.).

#### Dose series (**Fig. 5a**)

Each well was summarised by its median front over 175–180 h and scored as cleared when this exceeded 165 µm. The fraction cleared and the front position of the remaining, arrested wells are reported separately in Fig. 5a. The dose dependence was fitted by least squares to the medians of the arrested wells at 4–50 µg ml⁻¹ as L = a(c₀ − *c*\*) and compared with L = a ln(c₀/c*) and L = a(√c₀ − √c*), each with one fitted parameter and *c*\* fixed between 2 and 4 µg ml⁻¹ (from the planktonic MIC to the lowest tested dose that formed fronts); fit quality is R² = 1 − RSS/TSS, given as the range over *c*\* (Supplementary Note 1).

#### Filter chip (**Fig. 6**)

Both fronts were read from the same midline profile: the bottom front as the top edge of the shallowest counted run reaching the well bottom, and the main-channel front as the deep end of the deepest counted run above it (runs reaching the well bottom were counted whatever their length). Each lane was measured against its own well-bottom position (190, 182 and 197 µm). For Fig. 6e,f, time was counted from filter side breakthrough of polymyxin B killing front (*t*₀ = 51 h), and straight lines were fitted to the squared median distances. The response to growth arrest was the change in slope of these squared distances between 104–115 h and 119–130 h, around the media switch to GM1a at 117 h, reported per lane and for all 108 wells (sensitivity to the windows in Extended Data Fig. 10c).

### Front advance after the nitrogen and carbon switches

Wells with a visible crack through the biofilm (7 of 108 switched at 90 h and 16 of 108 switched at 48 h, each in one device) were excluded from the nitrogen-switch analyses, because without regrowth a crack stays open as a direct path to depth; with them included, *α* = 0.98 ± 0.08 instead of 1.00 ± 0.05. Time was counted from the switch (*τ* = *t* − *t*_switch_), and each condition was summarised by the median ± MAD across wells. *L² − Lₛ² = aτ*^α^ was fitted by least squares to the median front of each device, with *α* searched from 0.3 to 2.5 in steps of 0.005, *Lₛ the median front in the 15 h* before the switch, and the fit ending at the first frame at which the median front reached 190 µm. Devices were the unit of replication: *α* is the mean ± s.d. over the six devices, and *R*² of the straight line through *L*² against *τ*, given as the range over devices, is a supporting measure. The eradication time of a well was the time since the switch at which its front first reached 180 µm; wells that had not reached it by the end of the recording (3 of 101 and 22 of 92) entered the median at their last time point. For the carbon switch, each of the two devices was placed on its own time axis from PI entry (the last frame with a median front of 0 µm), and the same model was fitted from 6.25 h after PI entry to the first frame at which the median front reached 85% of its maximum depth, which ends the fit before cell motion resumes (36.25 h in device 1, in which motion was tracked).

### Mechanical catastrophes

Three catastrophes per device were picked by eye in the five devices under continuous polymyxin B (15 events), and the change in front position relative to the median over the 3–1 h before each catastrophe was summarised as the median every 3 h (Fig. 2b). For Extended Data Fig. 6, catastrophes were detected automatically in the front traces of all 180 wells: traces were smoothed with a running median over about 5 h, frames without a front after one had formed were interpolated, and an onset was a frame after which the smoothed front deepened within 3 h by at least 15 µm (and at least three times the baseline MAD) and stayed at least 7.5 µm deeper than the baseline for at least 4.5 h; onsets less than 5 h apart were merged. These criteria detected all 15 hand-picked events. Each event was assigned to one outcome class: returned (back within 10 µm of the baseline for 5 h), progressed to eradication (matched to an eradicated well’s departure, below), interrupted (next catastrophe within 40 h), recording ended, or settled deeper. Fractions are given over the events that could be followed for 40 h, and onsets on one device less than 3 h apart were grouped before summary curves were computed. A well was eradicated when its front reached 180 µm and stayed there for at least 10 h, to the end of the recording; its departure was the last frame with the front shallower than 80 µm, and a catastrophe was matched to it when its onset lay between 6 h before and 3 h after the departure. Eradications on one device less than 6 h apart counted as one event, and the chance level was the fraction of well–time points that lay in such a window around an onset.

### Biomass velocity

Biomass velocity was measured by manual tracking of individual PI-stained cells with the Fiji Manual Tracking plugin, at the frame interval of each experiment. Stage drift in the y axis, measured by tracking a static feature in the same way, was below 0.01 µm h⁻¹ (Extended Data Fig. 3e). Axial components were averaged across the well width in 5 µm bins along the well depth, and over wells and time windows as stated in the figure legends. After nitrogen switches, profiles could only be measured deeper than about 55 µm, because the front advanced too quickly nearer the opening.

### Packing texture

Texture was measured on the GFP image taken at polymyxin B addition. For each well, a region 80 µm wide centred on the well midline and 180 µm deep from the opening was background-subtracted (5th percentile of the frame), and the local coefficient of variation (CV = σ/μ) was computed in a 10 µm (31-pixel) square window with a uniform filter; pixels within one window of the region edge were discarded. The texture of a well was the median local CV over a shallow (0–90 µm) and a deep (90– 180 µm) half, less the one window width discarded at each region edge (10–90 and 90–170 µm in practice), and over four 45 µm depth bands for Fig. 4c. CV does not change with a uniform scaling of intensity, so it reports spatial organisation rather than brightness^4^: loosely packed populations, with bright cells separated by dark gaps, give a high CV (Extended Data Fig. 8a). Eradicated and surviving W3110 ΔcsgBA wells (front at 180 µm within the first cycle, 19.5–28.5 h after polymyxin B addition; 21 and 15 wells in one device) were compared with two-sided Mann–Whitney U tests, with AUC = *U*/(*n*_eradicated_ × *n*_survived_) as the effect size (Extended Data Fig. 8c). Strains were compared with devices as the unit (between-device variance from the three wild-type devices; Holm correction; Extended Data Fig. 8f).

### Kanamycin: time of death by depth

Kanamycin killing is patchy rather than front-like, so instead of a front we recorded, at each depth, the time at which PI first reached 15,000 a.u. (the death time of that depth; linear interpolation between frames). Profiles were taken along a vertical strip 80 µm wide centred on each well (36 long wells per dose, one channel per dose, frames every 1.5 h, first 75 h), rather than along the midline used for polymyxin B and chlorhexidine, and smoothed with a 7-point moving average along depth; the threshold was a fixed raw value, identical for all doses and well above the signal of live biofilm (at most about 7,900 a.u.). At the higher doses the dead biofilm became brittle and pieces near the opening were carried away by the flow; such depths reach the threshold late or never. A well was therefore excluded when more than a quarter of the depth points in its top 20 µm never reached the threshold within 75 h (4, 3 and 21 of 36 wells at 30, 40 and 50 µg ml⁻¹; any cut-off between 5% and 55% excludes the same wells; Extended Data Fig. 9c), leaving 32, 33 and 15 wells. Each well was reduced to the slope of a straight line through its death times against depth (h per 100 µm; a front moving inward at *v* µm h⁻¹ gives 100/*v*, so a faster front gives a smaller slope, and death at all depths at the same time gives 0), over the whole well and over its deeper half (90–180 µm, fixed before analysis). Medians are reported with distribution-free confidence intervals obtained by inverting the sign test: from the k-th smallest to the k-th largest value, with k the largest integer giving at least 90% coverage under the binomial (n, ½) null^5^ (ref. 5, section 3.6). Slopes were tested against zero with a two-sided sign test. Doses were compared with two-sided Mann–Whitney U tests. At 50 µg ml⁻¹, velocity was tracked in 24 wells (293 tracks), averaged per well and then across wells (mean and 95% confidence interval, t distribution) so that every well counted equally, and the share of PI-positive depths was computed in the 15 kept wells (Fig. 5d).

### Statistics and reproducibility

MAD is the median absolute deviation, reported unscaled. Devices are the unit of replication for the front-advance exponent *α* (six devices for the nitrogen switch, two for the carbon switch; mean ± s.d., with *R*² as the range over devices). Elsewhere wells are reported as distributions. Group comparisons use two-sided Mann–Whitney U tests, and within a kanamycin dose sign tests, with no margin. Dose response (Fig. 5a): *n* = 33, 33, 35, 35, 36, 36 and 35 wells at 4–100 µg ml⁻¹; least-squares fits to the medians, compared by *R*², without resampling. Synchronous catastrophes were grouped, and eradications less than 6 h apart on one device counted as one event. Filter chip: 108 wells in three lanes of 36 imaged in one run, reported per lane and pooled, without intervals. Software: Python 3.10, 3.12 and 3.13 with NumPy^6^, SciPy^7^, matplotlib^8^, and pandas^9^; Fiji (ImageJ2, v2.16.0/1.54p).

## Data availability

Data from image analysis necessary to replicate the figures will be made available in an online repository upon journal publication. Because of the size of the raw data, it will be made available on request.

## Code availability

Code for killing-front tracking, image analysis will be made available on GitHub at the time of journal publication.

