## Extended Data, Supplementary Note 1, Supplementary Table 1 for "Growth-driven advective ejection protects genetically susceptible biofilms from antibiotics and antiseptics"

for

Correspondence: w.postek@imperial.ac.uk; r.krishnakumar@imperial.ac.uk


##### Supplementary Videos

- Supplementary Video 1 — biofilms under continuous polymyxin B (GM10, 20 µg $ml^{-1}$, with PI) (Fig. 1).
- Supplementary Video 2 — nitrogen switch to aspartate (Fig. 3a–e).
- Supplementary Video 3 — carbon switch from LB to GM10/rhamnose (Fig. 3f–j).
- Supplementary Video 4 — switch from LB directly to GM10/glucose with polymyxin B and PI, without the 5 h adaptation: the front advances while the biomass stalls in the lag and retreats when growth resumes.
- Supplementary Video 5 — W3110 ΔcsgBA (no curli, no cellulose), full nitrogen-cycling experiment (Fig. 4).
- Supplementary Video 6 — chlorhexidine (Fig. 5b,e).
- Supplementary Video 7 — kanamycin (Fig. 5c,d,f).
- Supplementary Video 8 — filter chip, full experiment (Fig. 6).

### Extended Data Figures

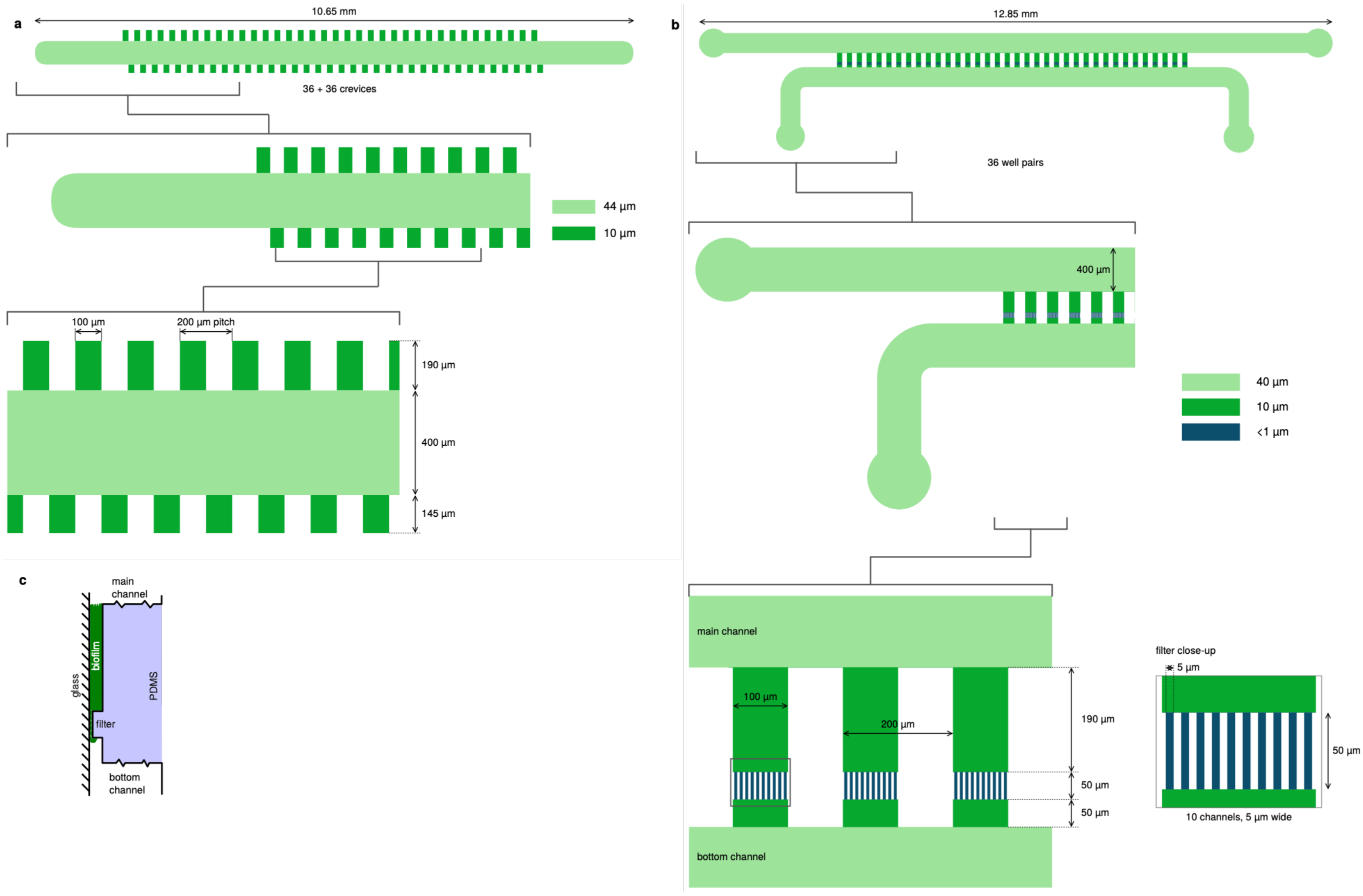



**Extended Data Fig. 1 | Microfluidic devices.** a, Microfluidic device used for Figures 1-5; each channel holds 36 wells 190 µm long, which were analysed, and 36 shorter wells (145 µm), which were not. b, Microfluidic device used for Figure 6, with the main channel and the bottom channel. c, Side view of a Figure 6 well along its axis (not to scale): the filter is a slit less than 1 µm high between the PDMS and the glass at the well bottom, joining the well to the bottom channel.

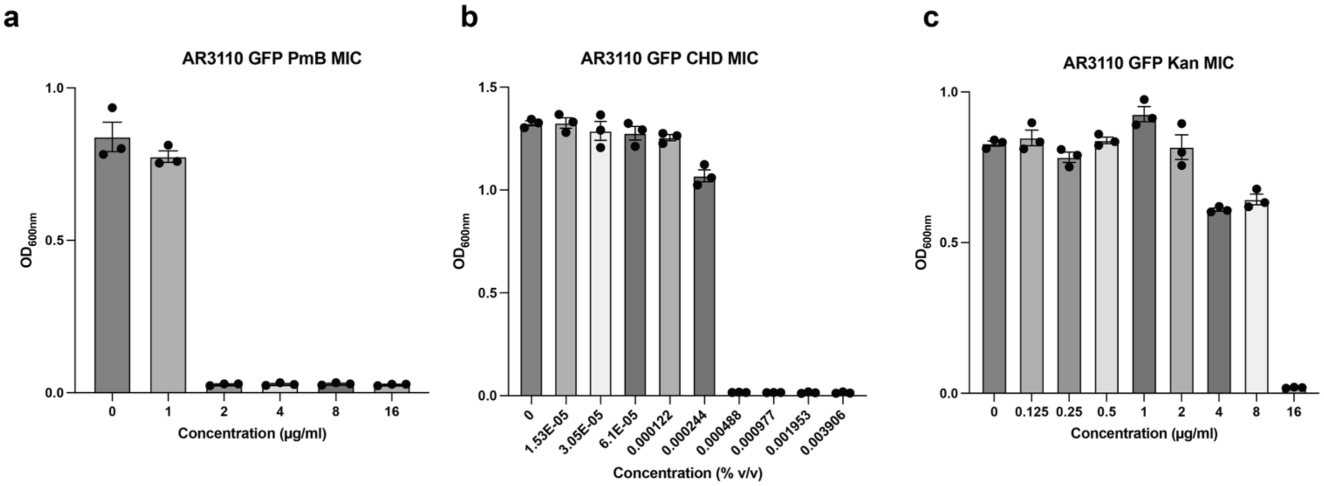


**Extended Data Fig. 2 |** Planktonic susceptibility of AR3110 GFP against chosen antimicrobials. Growth (OD600) after 24 h at 37 °C in GM10/glucose across a range of polymyxin B (a), chlorhexidine gluconate (b) and kanamycin (c) concentrations for AR3110 GFP. The MICs for polymyxin B, chlorhexidine gluconate and kanamycin were 2 µg $ml^{-1}$, 0.976 µg $ml^{-1}$ (0.000488% v/v of the 20% stock) and 16 µg $ml^{-1}$, respectively. The MIC was defined as the lowest concentration to prevent bacterial growth as measured by a spectrophotometer. Data are from three biological replicates.

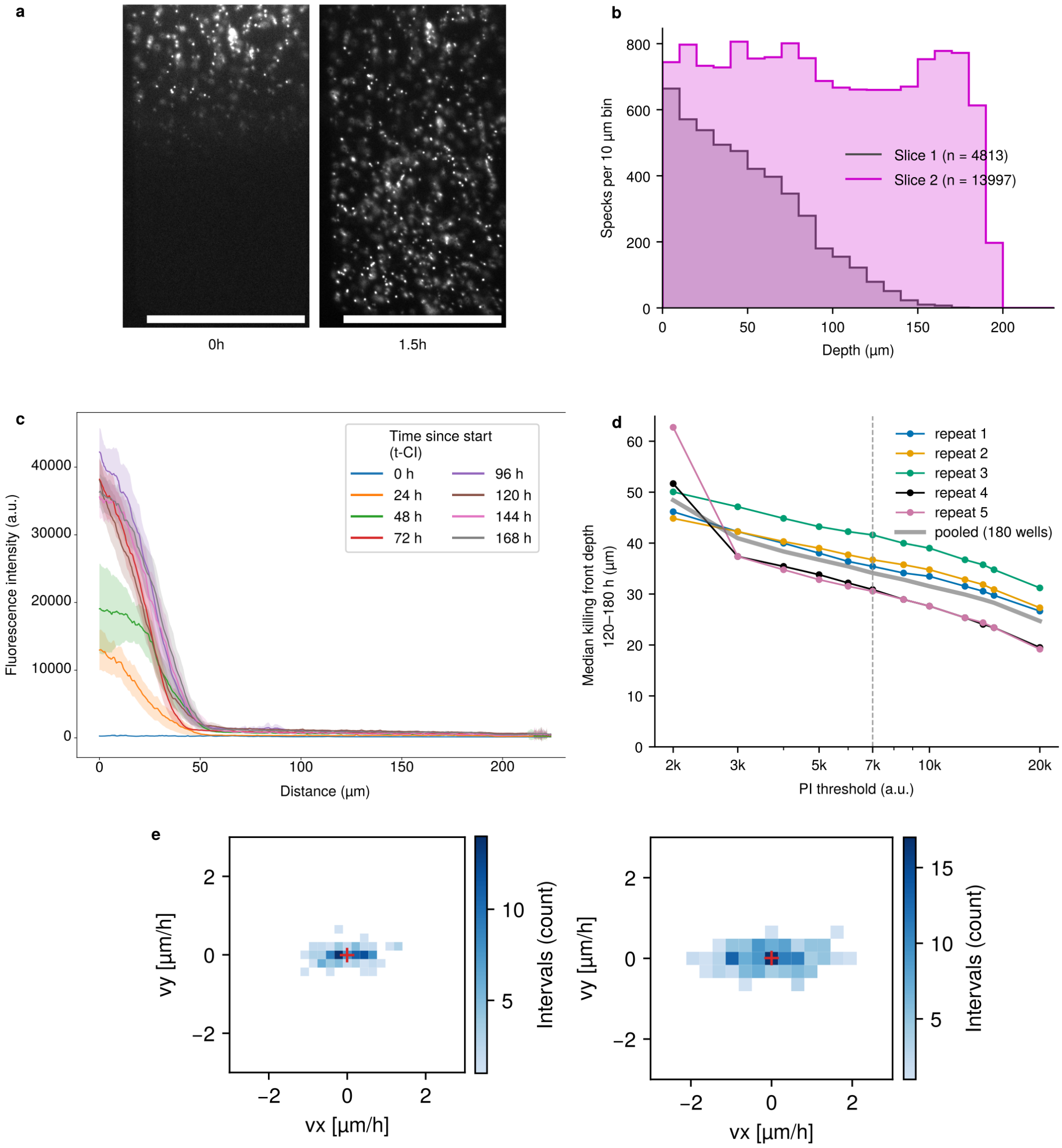



**Extended Data Fig. 3 | Propidium iodide reaches the full depth of the wells within 1.5 h and labels sparse dead cells, and the killing-front** position **is robust to the PI threshold; stage drift is negligible.** Repeat 1 of Fig. 1 (36 long wells; polymyxin B 20 µg $ml^{-1}$ with PI) unless stated. **a**, PI channel of one well (P28 right) at 0 h and 1.5 h after the start of exposure. Scale bars, 100 µm. **b**, PI-positive specks (pixels ≥ 700 a.u., any size) per 10 µm depth bin, pooled over the 36 wells, at 0 h (n = 4,813 specks; median 129 per well, range 0–332) and 1.5 h (n = 13,997; median 380 per well, range 249–607). At 0 h the counts fall with depth; at 1.5 h they are uniform to the well bottom, so PI reaches the full depth within 1.5 h, and sparse dead cells are present along the whole well before a killing front has formed. These cells served as tracers of biomass motion (Methods). **c**, Mean PI intensity along the well every 24 h from 0 to 168 h; shading, 95 % confidence interval over the 36 wells. PI stays near background in the living biofilm below the killing front, so extracellular DNA accessible to PI, if present there, was below detection. Pixels near the main channel saturate the camera at late times, so the peaks of those curves may be clipped. **d**, Equilibrium killing-front position (median over all wells and time points, 120–180 h) against the PI threshold, 2,000–20,000 a.u., for each of the five devices of Fig. 1 and pooled over 180 wells. Dashed line, threshold used throughout (7,000 a.u.; pooled front position 34.1 µm). Between 0.5 and 2 times this threshold the pooled front position stays within 28.9–38.4 µm, and all devices behave alike from about 3,000 a.u. Fronts are the deep end of the deepest contiguous above-threshold run at least 5 µm long or starting at the well opening (Methods). **e**, Stage drift. Apparent velocity of a static PDMS feature of the image, tracked by hand (Fiji Manual Tracking) in every frame of one well of repeat 1 (well P25; 1.5 h per frame; 124 intervals; left) and of one well of repeat 5 (well P48 right; 1 h per frame; 179 intervals; right). Each interval gives one velocity, the displacement between consecutive frames divided by the frame interval (0.325 µm per pixel); vx and vy, components along the image x and y axes. Colour, number of intervals per bin (bins one pixel per frame interval wide); red cross, mean. The mean drift was below 0.01 µm $h^{-1}$ in both wells, the net displacement over the experiment was 1.5 and 1.6 µm, and the feature never moved more than 3.5 µm from its starting position. Frame-to-frame scatter (s.d. 0.5 and 0.8 µm $h^{-1}$ along $x$, 0.2 and 0.3 µm $h^{-1}$ along $y$) averages out, so drift is negligible against biomass velocities of about 5 µm $h^{-1}$ near the main channel (Fig. 1f; Extended Data Fig. 4).

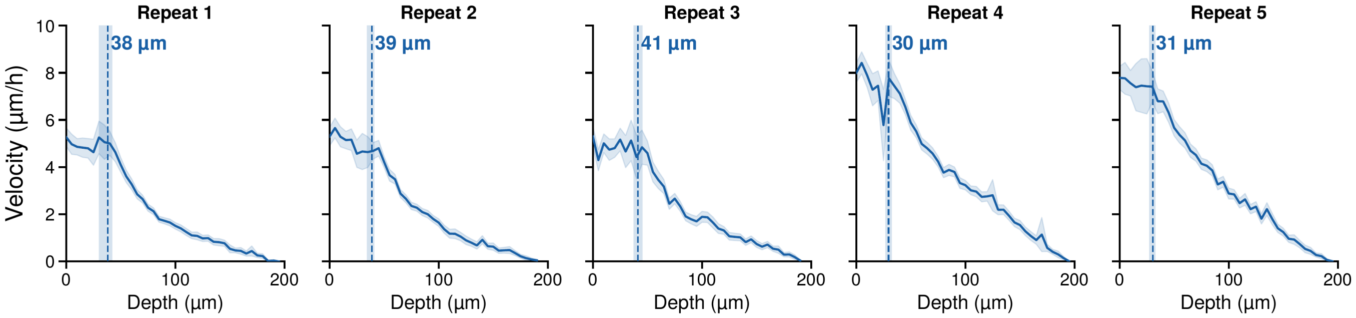


**Extended Data Fig. 4 | Biomass velocity profiles under polymyxin B.** Velocities from manual tracking of PI-positive cells (Methods); positive values point towards the main channel. Biomass velocity against depth under polymyxin B (20 µg $ml^{-1}$; 130–180 h) for the five devices of Fig. 1. Line, mean; shading, 95 % confidence interval; dashed line and band, median and interquartile range over wells of the killing-front position (130–180 h; wells with fronts deeper than 100 µm excluded); number, median front position. Fronts are the deep end of the deepest contiguous above-threshold run at least 5 µm long or starting at the well opening (Methods).

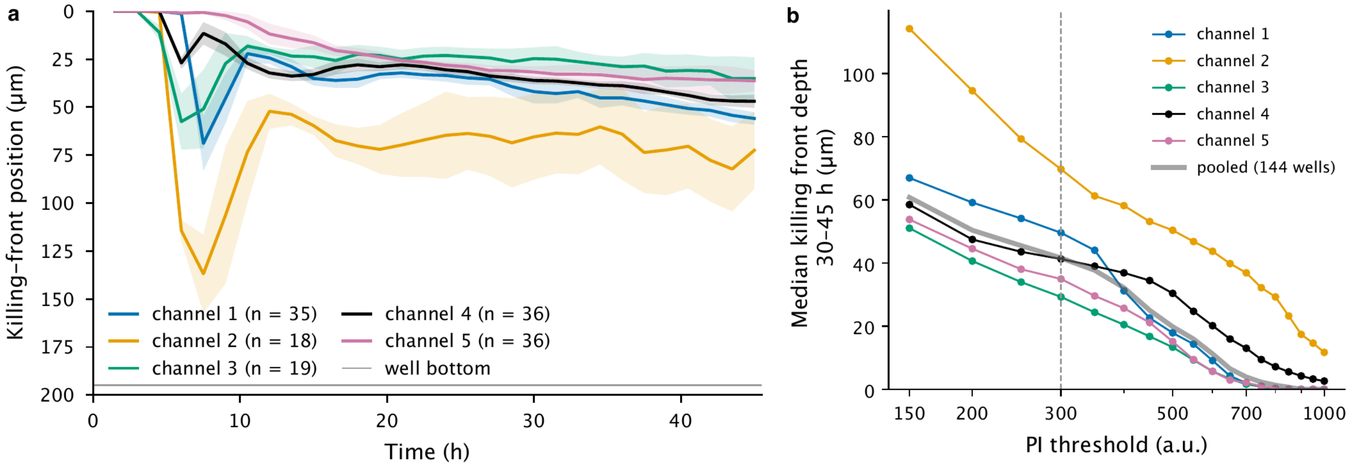



**Extended Data Fig. 5 | The uropathogenic strain CFT073 forms killing fronts under polymyxin B.** **a**, Killing-front position against time in *E. coli* CFT073 biofilms in GM10/glucose with polymyxin B (20 µg $ml^{-1}$) and PI, 0–45 h. One device, five channels (n = 35, 18, 19, 36 and 36 wells). Lines, median across wells; shading, MAD; grey line, well bottom. Wells whose biofilm was blown out during syringe handling are not shown (36 of 180; Methods). Fronts are the deep end of the deepest contiguous run of PI ≥ 300 a.u. at least 5 µm long or starting at the well opening; the threshold differs from that of Fig. 1 (7,000 a.u.) because the PI signal in these images is about 50 times lower (Methods). The front was first detected at a median of 6.0 h, no well was eradicated by 45 h, and over 30–45 h the median front was 41.6 µm deep pooled over the 144 wells (49.6, 69.7, 29.2, 41.3 and 34.9 µm in channels 1–5). The channels share one device, so their spread is not device-to-device reproducibility. **b**, Median killing-front position over 30–45 h against the PI threshold (150–1,000 a.u.), for each channel and pooled over the 144 wells; dashed line, threshold used in a (300 a.u.). The pooled depth is 50.4 µm at 200 a.u. and 32.2 µm at 400 a.u.; at higher thresholds the fronts move towards the main channel (6.5 µm at 650 a.u.) as the threshold approaches the PI level of the dead zone (≈ 660 a.u.).

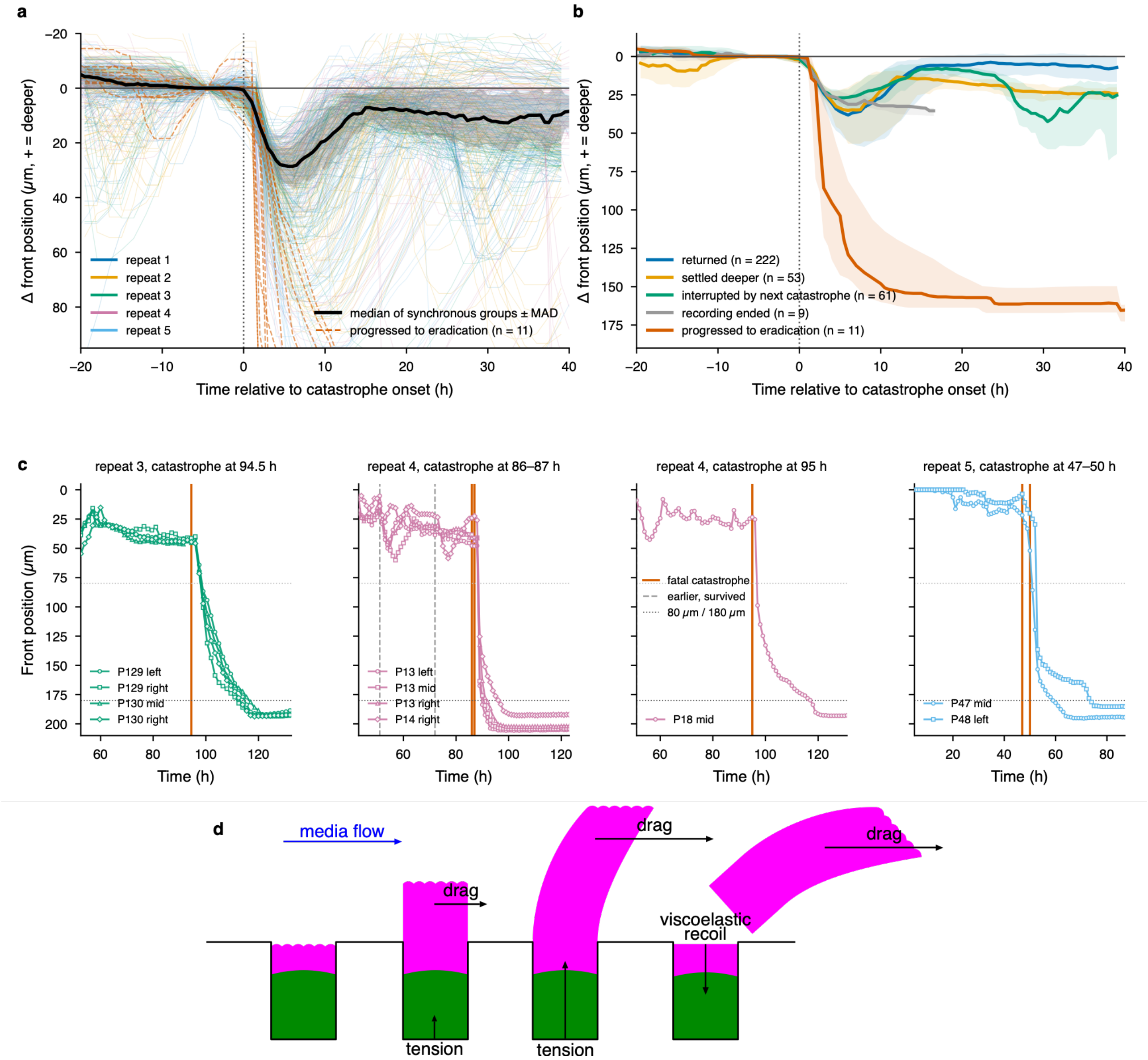


**Extended Data Fig. 6 | Killing fronts return after most mechanical catastrophes: all detected events by outcome.** a, Change in killing-front position relative to the pre-catastrophe baseline (median front 7.5–1.5 h before the onset), aligned to the onset of each automatically detected catastrophe in the five devices exposed continuously to polymyxin B (20 µg $ml^{-1}$; 180 wells; n = 356 of 359 catastrophes; a well with several catastrophes contributes one trace per catastrophe). Thin lines, individual events coloured by device; dashed red-orange lines, events that progressed to eradication (n = 11, one in each eradicated well); black line and band, median ± MAD across 35 synchronous groups. The median curve is deepest 29 µm below the baseline, 5.5 h after the onset. b, Median change in front position for each outcome class; bands, interquartile range; curves are drawn where at least half of the events of a class have data. Returned (blue, n = 222): the front came back to within 10 µm of the baseline and stayed there for 5 h; recovery time 8.2 h (MAD 3.2 h; n = 88 events with no other catastrophe in the well within 60 h). Settled deeper (orange, n = 53): followed for 40 h without returning; the front first won back a median 80 % (IQR 63–87 %) of its excursion and then stalled, 24 µm deeper than the baseline 30–40 h after the onset. Progressed to eradication (red-orange, n = 11). Interrupted by the next catastrophe within 40 h (green, n = 61) and recording ended within 40 h (grey, n = 9): outcome not scored. Of the 286 events that could be followed for 40 h, 222 (78 %) returned, 53 (19 %) settled deeper and 11 (4 %) progressed to eradication. Of the 275 events that did not progress to eradication, 97.8 % won back at least 20 % of their excursion. All 15 catastrophes of Fig. 2b, picked by eye, were detected. Positive values, deeper; plotted downward as in Fig. 2b. c, Killing-front position in the 11 wells eradicated during continuous polymyxin B exposure (Fig. 1e), one panel per independent eradication event (wells of the same event overlaid; repeat 3, green; repeat 4, pink; repeat 5, light blue). Orange lines, the catastrophe at which the front departed from its plateau; grey dashed lines, earlier catastrophes from which the wells recovered; dotted lines, 80 µm (level defining the departure) and 180 µm (eradication). The front reached 180 µm 2–22 h (median 15 h) after the departure; the largest frame-to-frame jumps were 23–123 µm in 1–1.5 h. d, Proposed sequence of a mechanical catastrophe. Growth extrudes biomass from the well into the main channel (magenta, dead; green, live), where the flow drags it; the extruded column lengthens and bends with the flow until it tears off and is carried away, and the biomass left in the well relaxes back into it, briefly reversing its motion (arrow into the well). Analysis as in Methods (‘Mechanical catastrophes’).

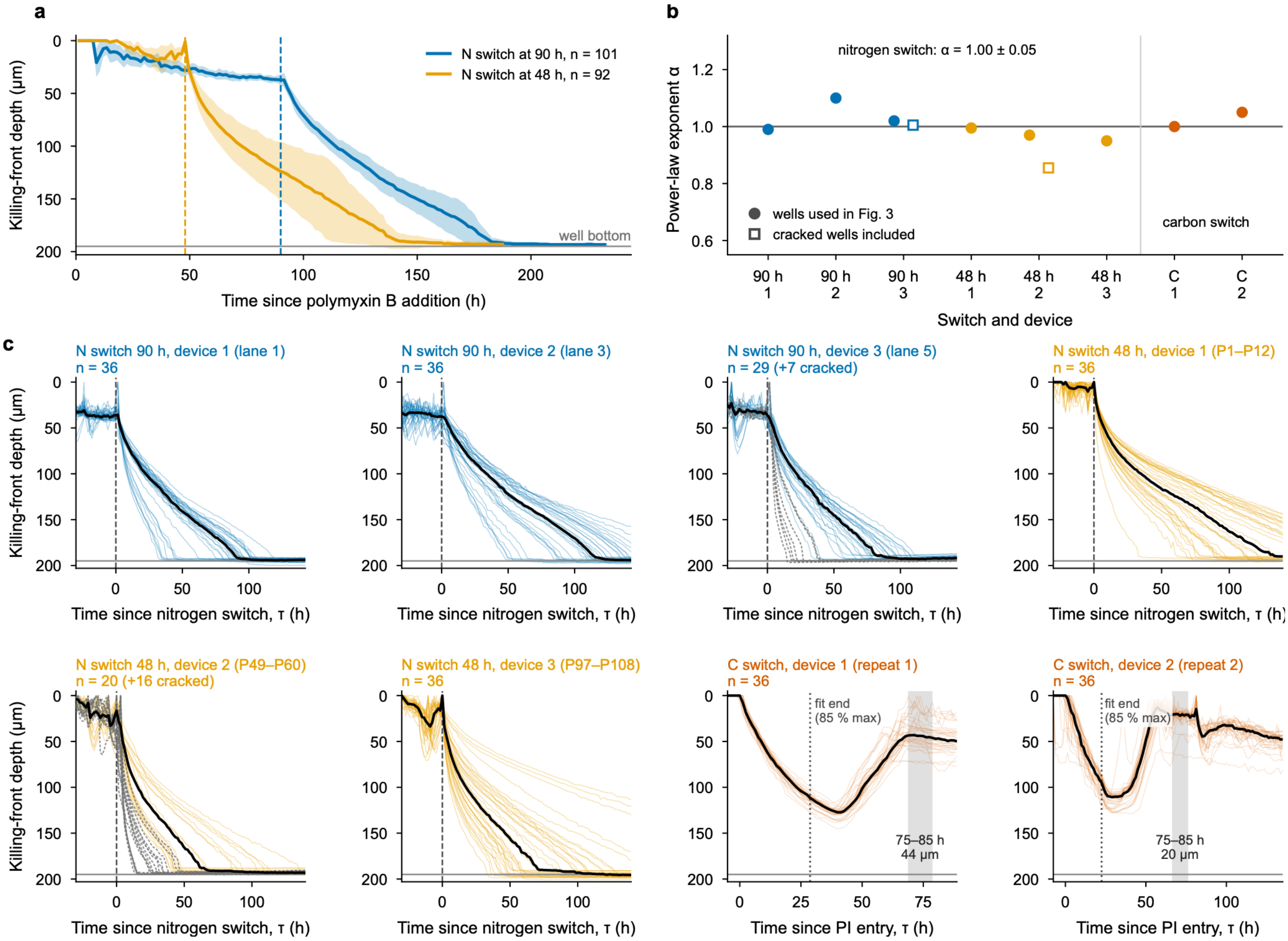


**Extended Data Fig. 7 | After motion arrest, the killing front advances as the square root of time in every device.** **a**, Killing-front position against time since polymyxin B addition (20 μg $ml^{-1}$) for the nitrogen switches to 1 mM aspartate at 90 h (blue; n = 101 wells) and to 3 mM aspartate at 48 h (orange; n = 92 wells), three devices each: the data of Fig. 3d before alignment at the switch (dashed lines). Lines, median; shading, MAD. **b**, Exponent $\alpha$ of the squared front position, $L^2 - L_s^2 = a\tau^\alpha$, for each device: six nitrogen-switch devices ($\tau$, time since the switch; $L_s$, median front in the 15 h before it; fit until the median front reached 190 μm) and two carbon-switch devices ($\tau$, time since PI entry; $L_s$, front 6.25 h after entry; fit up to the first frame at which the median front reached 85 % of its maximum depth). One point per device; no error bars. Filled circles, wells analysed in Fig. 3; open squares, the two devices with cracked wells, with those wells included. $\alpha = 1.00 \pm 0.05$ (nitrogen, mean ± s.d. of six devices; range 0.95–1.10) and $1.03 \pm 0.04$ (carbon, two devices); with its 16 cracked wells included, device 2 of the 48 h switch gives $\alpha = 0.86$ (0.97 without them). The corresponding straight-line fits of $L^2$ against $\tau$, with $\alpha$ fixed at 1, have slopes of $387 \pm 105$ $\mu m^2\ h^{-1}$ (nitrogen, mean ± s.d. of six devices; range 260–534) and 496 and 493 $\mu m^2\ h^{-1}$ (carbon). **c**, Front position of every well, one panel per device. Thin lines, wells; black line, median of the analysed wells; grey dashed lines, cracked wells. Carbon switch: dotted line, end of the fit window; grey band, 75–85 h of imaging, with the median front over that window (44.4 μm, MAD 8.4 μm, and 20.5 μm, MAD 2.0 μm; n = 36 wells each). **d**, Distance between each device's median front and the square-root law fitted to it, over the fit window of b (nitrogen, $L = \sqrt{(a\tau + b)}$ with a and b from a straight line fitted to $L^2$ against $\tau$; carbon, $L = \sqrt{(L_s^2 + a\tau)}$). Root-mean-square distance 1.6–4.1 μm for the nitrogen devices and 0.8–1.6 μm for the carbon devices; the largest deviations (up to 17 μm) fall in the first 10 h after the switch, and later points lie within 7 μm of the curve. Fronts are the deep end of the deepest contiguous above-threshold run at least 5 μm long or starting at the well opening (Methods). Wells with a visible crack through the biofilm (7 at 90 h, 16 at 48 h) are excluded from the analysis of Fig. 3 (Methods). Analysis as in Methods (‘Front advance after the nitrogen and carbon switches’).

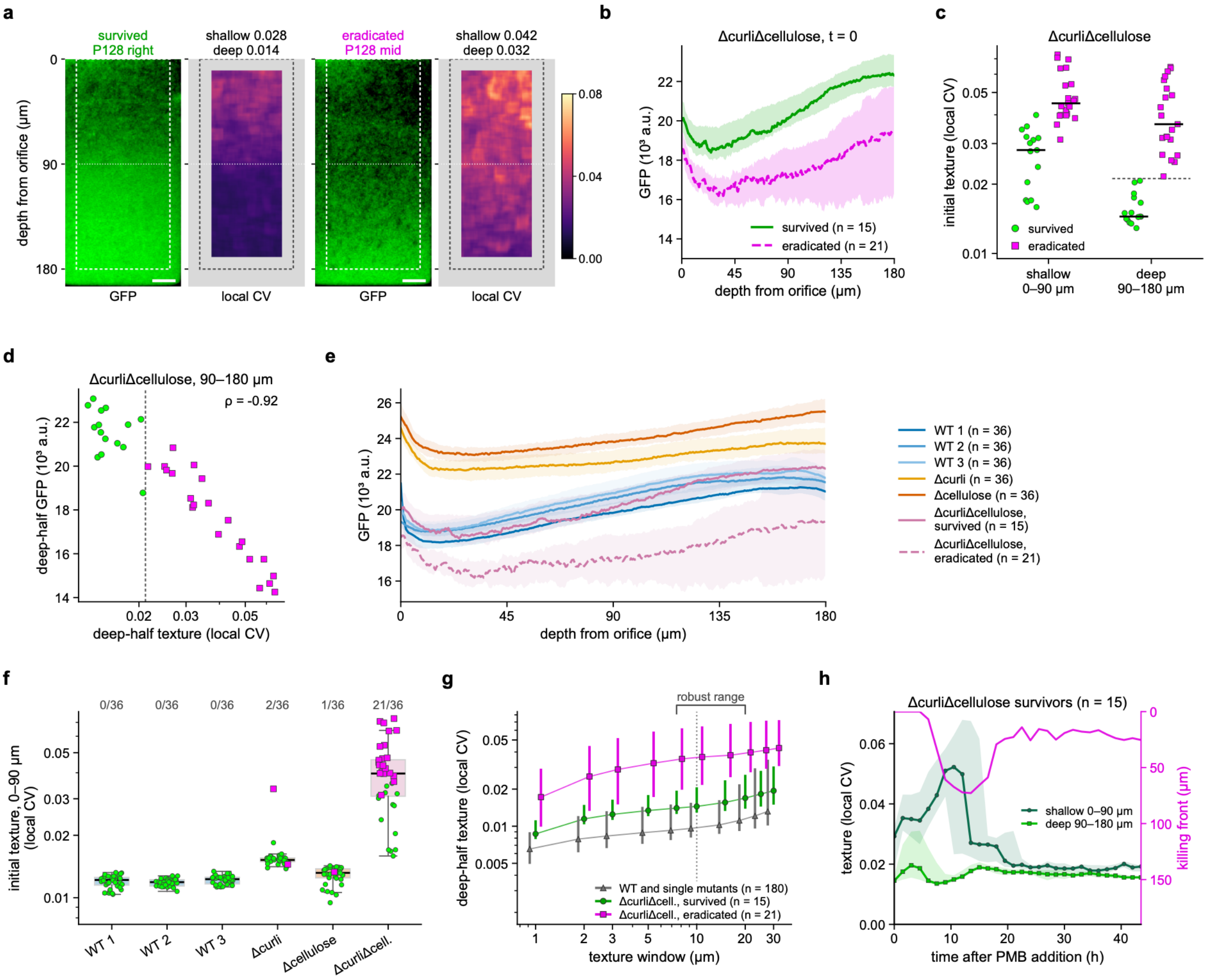



**Extended Data Fig. 8 | Loose cell packing, measured as GFP texture, marks the ΔcurliΔcellulose biofilms that are eradicated.** Cycling experiment of Fig. 4 (polymyxin B, 20 µg $ml^{-1}$, with PI; nitrogen source alternated between ammonium chloride and aspartate): wild-type AR3110 (three devices), Δcurli (AR3110 ΔcsgBA), Δcellulose (W3110) and ΔcurliΔcellulose (W3110 ΔcsgBA) (one device each); $n = 36$ wells per device. All texture and GFP values are from the first image, before polymyxin B addition, except in h. **a**, Two neighbouring ΔcurliΔcellulose wells, one that survived and one eradicated (killing front at the well bottom 21 h after polymyxin B addition). Left of each pair, background-subtracted GFP (same display range for both wells); right, local coefficient of variation (CV) of GFP in a 10 µm (31 px) sliding window; the map omits one window width at its edges. Dashed rectangle, region analysed (80 µm wide, 0–180 µm from the main channel); dotted line, boundary between the shallow (0–90 µm) and deep (90–180 µm) halves. Numbers, median local CV (texture) of each half. Scale bars, 20 µm. **b**, GFP fluorescence along the well, surviving ($n = 15$) and eradicated ($n = 21$, dashed) ΔcurliΔcellulose wells. Line, median; shading, interquartile range. **c**, Texture of the shallow and deep halves of each ΔcurliΔcellulose well; bars, median. Shallow half, 0.028 (survived) vs 0.045 (eradicated), AUC = 0.97, $P = 2 \times 10^{-6}$, with overlap; deep half, 0.014 vs 0.036, AUC = 1.00, $P = 5 \times 10^{-7}$, without overlap (highest survivor 0.0207, lowest eradicated well 0.0216); two-sided Mann–Whitney U test. Dashed line, texture threshold of Fig. 4d (0.0211, midway between the two). **d**, Deep-half texture against deep-half GFP for the same wells (Spearman $\rho = -0.92$). Survivors were both smoother and brighter; GFP separated the outcomes less completely (AUC = 0.97; 10 wells in the range where the two groups overlap). **e**, GFP along the well for every device, as in b. GFP depends on strain brightness and background and is not compared between strains. **f**, Texture of the shallow half of every well, on the same axis as Fig. 4d (deep half). Numbers, eradicated/total wells. Fold change relative to the wild type (device as the unit, between-device variance estimated from the three wild-type devices; Holm-corrected over the three mutants): Δcurli 1.30 ($P = 0.008$), Δcellulose 1.07 ($P = 0.058$), ΔcurliΔcellulose 3.07 ($P = 0.001$). **g**, Deep-half texture against the size of the texture window, 1–30 µm. Bars, range of the wells; markers, median; wild-type and single-mutant wells pooled ($n = 180$). Dotted line, the 10 µm window used throughout. Within the bracketed range (7.5–20 µm) every surviving ΔcurliΔcellulose well and every wild-type and single-mutant well is less textured than every eradicated ΔcurliΔcellulose well; the deep-half AUC is at least 0.994 at every window. **h**, Texture of the shallow and deep halves of the 15 surviving ΔcurliΔcellulose wells during the first 43.5 h of polymyxin B exposure (left axis; median and interquartile range) and their median killing front (right axis, inverted; PI above 35 % of each well's PI range, deep end of the deepest contiguous run at least 5 µm long or starting at the well opening). Shallow-half texture rose from 0.029 to 0.052 at 10.5 h, while the killing front was in the well, and fell to 0.027 by 13.5 h; in each well this fall followed the deepest front position by 0–6 h (median 3 h; $r = 0.97$ between the two times, $n = 15$). Texture analysis as in Methods (‘Packing texture’).

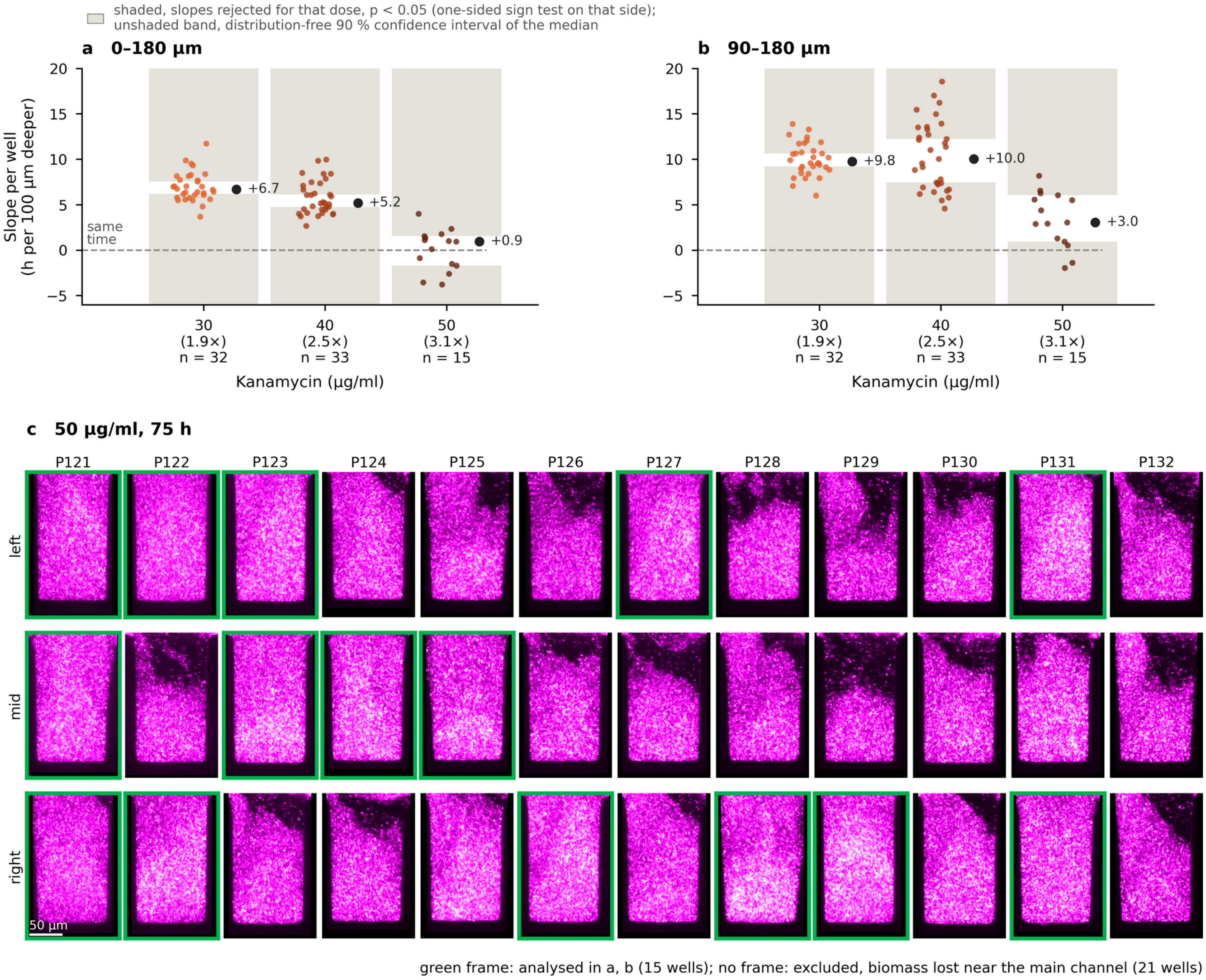


**Extended Data Fig. 9 | Kanamycin killing progresses inward through the wells at every dose, fastest at 3.1×** MIC. **a**, **b**, Slope of death time against depth in each analysed well, over the whole well (0–180 µm; **a**) and over its deeper half (90–180 µm; **b**), at 30, 40 and 50 µg $ml^{-1}$ kanamycin (1.9, 2.5 and 3.1× MIC). The death time of a depth is the time at which raw propidium iodide (PI) fluorescence first reached 15,000 a.u. in the Fiji depth profile of an 80-µm-wide strip centred on the well (the wells of Fig. 5c); the slope is that of a least-squares line through a well’s death times, in hours per 100 µm deeper. A killing front moving inward at $v$ µm $h^{-1}$ gives $+100/v$; dashed line, 0, death at all depths at the same time. Points, one well; black, median, with its value. Shaded, slopes rejected for that dose at $p < 0.05$ (one-sided sign test on that side); both directions are shaded in both panels, so the unshaded band is the distribution-free 90 % confidence interval of the median (order statistics 11 and 22 of 32, 12 and 22 of 33, and 4 and 12 of 15; coverage 95.0, 92.0 and 96.5 %). $n = 32$, 33 and 15 wells, from one channel per dose in a single run; wells that had lost biomass near the main channel were excluded (**c**; Methods). Over the whole well the median slopes [90 % CI] were +6.7 [6.2, 7.6], +5.2 [4.7, 6.1] and +0.9 [−1.7, 1.5] h per 100 µm. At 50 µg $ml^{-1}$ the whole-well slope is not distinguishable from zero (9 of 15 wells above zero; two-sided sign test, $p = 0.61$): the median death time over the kept wells ran from 32.1 h at 50 µm to 36.7 h at 178 µm, so 4.6 h separated the first depth to die from the last, against 11.8 h (38.6 to 50.5 h) and 11.3 h (36.8 to 48.1 h) at 30 and 40 µg $ml^{-1}$, where the first depth to die was the well opening rather than 50 µm. No depth is censored: every kept well crossed the threshold at every depth. Over the deeper half they were +9.8 [9.2, 10.7], +10.0 [7.4, 12.2] and +3.0 [1.0, 6.1] h per 100 µm: at 50 µg $ml^{-1}$ death still progressed inward through the deeper half (13 of 15 wells above zero; two-sided sign test, $p = 0.007$), about three times faster than at the lower doses. The flatter whole-well slope at 50 µg $ml^{-1}$ reflects later death in the outer ~35 µm of most wells. 50 versus 30 µg $ml^{-1}$, two-sided Mann–Whitney U test, $p < 10^{-6}$ over both ranges. Analysis as in Methods (‘Kanamycin: time of death by depth’). **c**, PI fluorescence of every well at 50 µg $ml^{-1}$ at 75 h, the end of the analysis window (12 stage positions × 3 neighbouring wells; main channel at the top; same display range for all wells). Wells in which more than a quarter of the depth pixels in the outer 20 µm never reached the PI threshold within 75 h had lost biomass near the main channel and were excluded (no frame; 21 of 36); green frames, wells analysed in **a** and **b** (15 of 36). The same rule excluded 4 and 3 of 36 wells at 30 and 40 µg $ml^{-1}$. Scale bar, 50 µm.

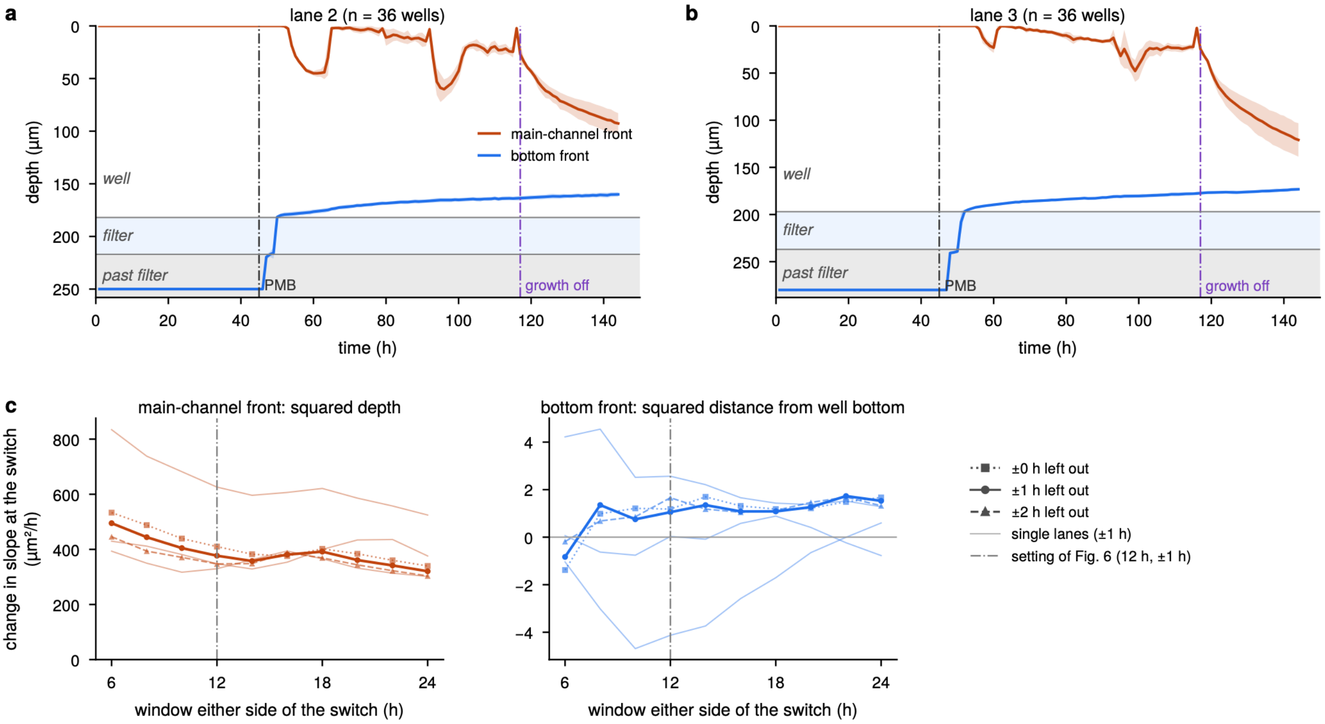



**Extended Data Fig. 10 | Filter chip: replicate lanes, and the switch response does not depend on the analysis window.** **a**, **b**, Killing fronts in lanes 2 (a) and 3 (b) of the filter chip (lane 1 is Fig. 6c). Position (from the main channel; median ± MAD over 36 wells) of the main-channel front (orange) and the bottom front (blue); shading, filter and past-filter regions; dash-dotted lines, polymyxin B from both channels (45 h) and the nitrogen switch to growth arrest (117 h). The chip is shown in Extended Data Fig. 1b,c. c, Change at the nitrogen switch in the slope of the squared position of the main-channel front and of the squared distance of the bottom front from the well bottom (slope over a window after the switch minus the slope over an equal window before it) for windows of 6–24 h either side, with 0 h (squares, dotted), 1 h (circles, solid) or 2 h (triangles, dashed) around the switch left out. Left, main-channel front; right, bottom front (different y scales). Thick lines, median of all 108 wells (three lanes of 36); thin lines, the three single lanes for the ±1 h setting. Dash-dotted line, the setting used in Fig. 6 (12 h windows, ±1 h left out). With this setting, the slope for the main-channel front was 1 $\mu m^2\ h^{-1}$ in the 12 h before the switch and 378 $\mu m^2\ h^{-1}$ in the 12 h after it (change per lane +330, +348 and +626 $\mu m^2\ h^{-1}$), and that for the bottom front 4.4 and 5.5 $\mu m^2\ h^{-1}$ (change +1.1 $\mu m^2\ h^{-1}$; per lane +0.03, +2.6 and −4.1 $\mu m^2\ h^{-1}$); medians of 108 wells. Across all 30 settings the main-channel response was +304 to +533 $\mu m^2\ h^{-1}$ and the bottom response −1.4 to +1.7 $\mu m^2\ h^{-1}$; the smallest main-channel response is 175-fold the largest bottom response (53-fold comparing single lanes). The main-channel response becomes smaller with longer windows because the main-channel front decelerates after the switch. Methods (‘Killing-front tracking’, Filter chip).

### Supplementary Note 1 for Growth-driven advective ejection protects genetically susceptible biofilms from antibiotics and antiseptics: Scaling of the steady-state killing-front depth with antimicrobial dose


Witold Postek, Logan Rolls, Sivaramesh Wigneshweraraj, Ravinash Krishna Kumar


#### 1. Purpose and observations used

The steady-state depth of the polymyxin B killing front rises with dose over 4–50 µg $ml^{-1}$ (Fig. 5a). We asked if this relation is informative as to how the drug behaves in the dead zone between the main channel and the killing front. There are three textbook cases [1-3] of which one shows a linear dependence of the steady state position of a concentration front on the supplying concentration. It assumes that drug is removed at the front itself and not in the layer behind it, which is already saturated. In our wells that layer is the dead biomass, which growth pushes into the main channel, carrying bound drug out of the well and returning unoccupied binding sites to the front. It implies that between the main channel and the killing front, all binding sites are filled by polymyxin B, and the concentration gradient of unbound polymyxin B falls linearly between the main channel and the killing front. The behaviour of polymyxin B in the biomass is more nuanced than this [4], but the observed dose dependence is consistent with the linear case, which is the model illustrated in Fig. 5g.

It uses three observations: 1) Killing fronts reach a stationary depth while cells below them keep dividing (Fig. 1). 2) The stationary depth increases linearly with polymyxin B concentration over 4–50 µg $ml^{-1}$ (2–25× planktonic MIC; Fig. 5a). 3) Between the main channel and the killing front, biomass moves outwards at a uniform speed, as expected for dead cells that no longer divide and are pushed as a block by growth below (Extended Data Fig. 4).

#### 2. Set-up and notation

We treat a well as one-dimensional, with depth $y$ measured from the main channel ($y = 0$) towards the well bottom, as in the main text (Supplementary Fig. 1a). Quantities vary only with depth: concentrations and the binding capacity $S$ are per unit volume of biomass, and fluxes are per unit cross-sectional area of the well. The concentration at the well opening at $y = 0$ is taken to equal that in the main channel, $c(0) = c_0$. Free drug diffuses with flux $-D\,\mathrm{d}c/\mathrm{d}y$ (Fick’s first law [1, Eq. 1.1, p. 2]).

| Symbol | Meaning | Units |
| :---: | --- | --- |
| $y$ | Depth from the main channel | µm |
| $c(y)$ | Free antimicrobial concentration | µg $ml^{-1}$ |
| $c_0$ | Concentration in the main channel (dose) | µg $ml^{-1}$ |
| $c^*$ | Free concentration at which cells reach a lethal load, i.e. at the killing front | µg $ml^{-1}$ |
| $S$ | Binding capacity: amount of drug the biomass can hold per unit volume | µg $ml^{-1}$ |
| $D$ | Effective diffusion coefficient of free drug in the biomass | $µm^2$ $h^{-1}$ |
| $L$ | Depth of the killing front | µm |
| $u$ | Outward speed of the biomass: uniform in the dead zone (dead zone is $0 < y < L$), and falling with depth below the front | µm $h^{-1}$ |
| $F$ | Flux of free drug removed at the front | µg $ml^{-1}$ µm $h^{-1}$ |

For polymyxin B, a cell’s binding capacity exceeds its lethal load: the drug accumulates on lipid A super-stoichiometrically, well past the amount needed to kill, and keeps accumulating [5]. We treat the PI-positive killing front and the front at which binding sites fill as one boundary. They need not coincide, and we treat this as an idealisation.

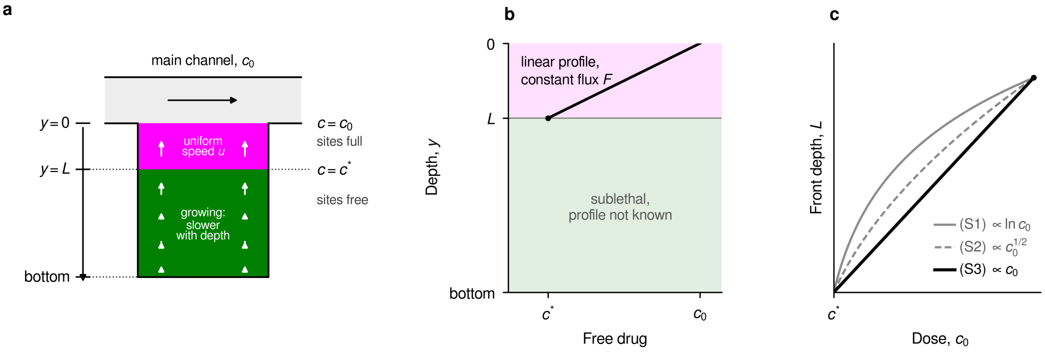


Supplementary Fig. 1 | Geometry and scaling of the killing front. a, A well of growing biomass opens to the main channel at y = 0, where the concentration is c0. Dead biomass (magenta, 0 < y < L) has its binding sites full and, no longer dividing, is pushed outwards as a block at uniform speed u by the growing biomass below (green), whose speed falls with depth. b, With the binding sites behind the front (0 < y < L) full, nothing removes drug there, so free drug falls linearly across the dead zone and the same flux F crosses every depth within it; the front sits where the concentration reaches c*. c, Steady-state front depth against dose for the three removal laws of Section 3: removal proportional to concentration (S1), at a fixed rate throughout the penetrated layer (S2), and none within the layer with removal at its far edge (S3). Curves are schematic and anchored to the same front depth at the top dose, as the three scaling laws are in Section 3; all three reach zero depth at c*, not at zero dose.

#### 3. Three steady-state penetration laws

We look at three textbook cases of diffusive penetration in 1D at steady state with continuous supply from one side. The question important to the advective ejection mechanism is how the drug is removed from the system.

**Removal proportional to concentration (first order).** If drug is removed at a rate $kc$ per unit volume, the steady state ($dc/\mathrm{d}t = 0$) of the irreversible-reaction equation [1, Eq. 14.6, p. 329] is $D\,\mathrm{d}^2c/\mathrm{d}y^2 = kc$. With $c = c_0$ at the main channel and the well deeper than the length $\sqrt{D/k}$ over which the free concentration falls, the concentration profile is $c = c_0 \exp\left(-y\sqrt{k/D}\right)$ [1, Eq. 14.49, p. 335]. The front, where $c = c^*$, $y = \mathrm{L}$, then lies at

$$L = \sqrt{D/k}\,\ln\left(\frac{c_0}{c^*}\right). \quad \text{(S1)}$$

The same logarithmic scaling arises with no reaction, for unbound drug carried outwards by moving biomass. With flux J = − D dc/dy − uc and nothing removing drug below a closed well bottom, J = 0 at steady state, so the profile is

$$c(y) = c_0 \exp\left(-\frac{1}{D}\int_0^y u\ \mathrm{d}y'\right).$$

Where u is uniform, as in the dead zone (observation 3), setting c(L) = c* returns (S1) with decay length D/u in place of √(D/k). In living biomass u falls with depth, so the decay there is slower; D/u taken at the speed near the main channel, where biomass moves fastest, is the shortest decay length possible.

**Removal at a fixed rate throughout the penetrated layer (zero order).** If drug is removed at a constant rate $k_0$ per unit volume wherever it is present, it penetrates to a depth $a = (2Dc_0/k_0)^{1/2}$ [3, Eq. 3, p. 1488], the classic result for oxygen in respiring biofilms. The front lies at

$$L = \sqrt{2D/k_0}\,\left(\sqrt{c_0} - \sqrt{c^*}\right). \quad \text{(S2)}$$

**No removal within a layer, fixed removal at its far edge.** A medium whose binding sites fill irreversibly and so rapidly in comparison to the rate of diffusion that the immobilization can be considered instantaneous, develops a sharp boundary between saturated material and material the drug has not reached, with no further uptake behind it [1, §13.1, p. 286]. Nothing is then removed between the main channel and the front, so the dead zone is a source-free layer at steady state between fixed concentrations

$c_0$ at $y = 0$ and $c^*$ at $y = \mathrm{L}$: $\mathrm{d}^2c/\mathrm{d}y^2 = 0$ in the dead zone, the concentration falls linearly, and the flux is the same through every section of it, $F = D(c_0 - c^*)/L$ [1, §4.2, Eqs 4.1–4.4, p. 44]. The front lies at

$$L = \frac{D\,(c_0 - c^*)}{F}. \quad \text{(S3)}$$

(S1) and (S2) are concave in $c_0$. Only (S3) is linear. The measured dependence is linear (Fig. 5a). We compared the three laws with the same $c^*$ (planktonic MIC at 2 µg $ml^{-1}$) and the same observed front at 50 µg $ml^{-1}$ (the median of the wells that arrested at that dose; a quarter of wells cleared there, Fig. 5a), which fixes each prefactor outright and leaves the other five doses (4, 10, 20, 30, 40 µg $ml^{-1}$) as predictions: the root-mean-square residuals over those five doses are 39.0 µm (S1), 21.5 µm (S2) and 6.5 µm (S3). Fitting instead by least squares to the medians, with $c^*$ between the planktonic MIC and the lowest tested dose, gives $R^2 = 0.99$ for (S3), 0.91–0.95 for (S2) and 0.73–0.85 for (S1) (Methods). The two differ: the residuals above are predictions with no free parameter, the $R^2$ values are fits. The planktonic MIC is a lower bound for $c^*$, not a measurement of the free concentration at which cells die inside the biomass.

This is the picture drawn in Fig. 5g. It does not establish that removal occurs only at the front, nor fix the molecular detail of how polymyxin B is held in the dead biomass. Below the front, live cells still have free binding sites, so drug there is sublethal (Supplementary Fig. 1b).

Fick’s law as used here describes a stationary layer, as do the penetration models cited here [2, 3], whereas the dead zone moves outwards. Free drug carried outwards with the biomass would bend the dependence towards the logarithmic law; we do not resolve how much is carried out. Bound drug is different: the moving biomass carries it out of the well and brings unoccupied binding sites to the front. Without that resupply the front would not stop: in biomass that is not moving, the sites nearest the front fill and the boundary advances until the drug reaches the bottom (Figs 3 and 6).

Bound on a depth-dependent lethal concentration. The main text tests whether the local lethal concentration $c^*$ depends on depth by fitting $L^2 - L_s^2 = a\tau^{\alpha}$ after growth arrest (Methods). Integrating the front equation above with $c^*$ rising linearly with depth, $c^*(y) = c^*(0)[1 + (r - 1)y/L_w]$, where r is the ratio across a well of length $L_w$ = 190 µm, makes the advance sublinear in $\tau$. Taking $c_0$ = 20 µg $ml^{-1}$, $L_s$ = 34 µm and $c^*(0)$ at the planktonic MIC of 2 µg $ml^{-1}$, a twofold rise ($r = 2$) gives $\alpha = 0.99$ and a threefold rise $\alpha = 0.97$; with $c^*(0)$ at the lowest tested dose of 4 µg $ml^{-1}$ the same rises give $\alpha = 0.97$ and 0.93. The measured $\alpha = 1.00 \pm 0.05$ is therefore consistent with a rise of at most about two- to threefold across a well, and bounds rather than excludes a lethal concentration that depends on depth. The bound is not sharp: it depends on $c^*(0)$ and on the depth range over which the fit is taken, and restricting the fit to the range the fronts actually traverse weakens it.

#### 4. Large and small cellular sinks

The linear regime requires a binding capacity well above the dose. Converting published site counts into a capacity per unit volume puts polymyxin B inside that regime and kanamycin outside it.

A Gram-negative cell binds about $10^6$ polymyxin B molecules [7, 8]. Densely packed biomass holds roughly $5 \times 10^{11}$ cells $ml^{-1}$ (cells of about 1 $µm^3$ at a volume fraction of about 0.5; Stewart uses $4 \times 10^{11}$ cells $cm^{-3}$ in a hypothetical example [3, p. 1489]). That is $5 \times 10^{17}$ molecules $ml^{-1}$, or $S \approx 8 \times 10^{-7}$ mol $ml^{-1}$, which is about 1 mg $ml^{-1}$ at a polymyxin B molar mass of 1,200 g $mol^{-1}$. That capacity is far above every dose used here (maximum used 50 µg $ml^{-1}$), so the biomass sits well inside the saturating regime in which the Section 3 treatment holds, with $S/c_0$ at 20–250 for the range 50 to 4 µg $ml^{-1}$, respectively. Chlorhexidine-killed cells likewise retain enough drug to kill a fresh population [6], but that adsorption is a reversible equilibrium and no chlorhexidine capacity is used quantitatively here.

Kanamycin’s high-affinity target is the ribosome, which binds one dihydrostreptomycin (aminoglycoside like kanamycin) molecule per particle [9] and numbers fewer than about $10^4$ per slowly growing cell [10], which at $5 \times 10^{11}$ cells $ml^{-1}$ gives $5 \times 10^{15}$ molecules $ml^{-1}$, $S \approx 8 \times 10^{-9}$ mol $ml^{-1}$, about 4 µg $ml^{-1}$ at kanamycin’s 485 g $mol^{-1}$. That is below the doses used (30-50 µg $ml^{-1}$, $S/c_0$ 0.13-0.08, respectively).

A small sink therefore cannot hold a front for any appreciable time: penetration time rises with the ratio of binding capacity to concentration (Stewart’s ρ, Eq. 18) [2, p. 2520], and kanamycin’s ratio is two orders of magnitude below polymyxin B’s, so the drug should reach every depth rapidly. That is what kanamycin does, stopping biomass motion at all depths together and then killing all depths together (Fig. 5c,d).

#### 5. Assumptions and scope

Assumptions. The front is at steady state (observation 1). The sites filled behind the front ($0<y<L$) stay filled while growth carries that biomass out, as in irreversible immobilization idealisation [1, §13.1, p. 286]; how well this holds over the longer crossing times at the highest doses is not tested here, and for chlorhexidine it is an idealisation, since its adsorption is reversible [6]. $D$ and $c^*$ do not depend on dose. The argument predicts no absolute front position across devices, since $D$, $S$, $c^*$ and $F$ can differ between runs in ways this work does not capture. A dose-independent $F$ means growth delivers unoccupied capacity to the front at the same rate at every dose; whether biomass velocity and capacity are each unchanged with dose or change in compensating ways is not tested here: velocities were measured at 20 µg $ml^{-1}$ and, in few wells, at 40 µg $ml^{-1}$, and differ by about a third, which is within the spread between devices at a single dose. That $F$ changes little with dose is therefore an inference from the observed linearity, not an independent measurement.

**Where the argument should fail.** Near the well bottom, little growing biomass remains below the front, so growth may no longer deliver binding capacity at the same rate and the front can run to the bottom. Clearance became common at the highest doses (Fig. 5a).

#### References



### Supplementary Table 1

for

#### Growth-driven advective ejection protects genetically susceptible biofilms from antibiotics and antiseptics


Witold Postek, Logan Rolls, Sivaramesh Wigneshweraraj, Ravinash Krishna Kumar

Correspondence: w.postek@imperial.ac.uk; r.krishnakumar@imperial.ac.uk


**Supplementary Table 1 |** Media, antimicrobial doses, switch times and frame intervals of every experiment.

All media at 270 µl $h^{-1}$ and 22 °C; LB establishment 60–72 h unless stated; PI in every antimicrobial medium at 3 µM. glc, glucose; PMB, polymyxin B; CHG, chlorhexidine gluconate. Media compositions are in Methods.

| Experiment | Figure | Before antimicrobial | Antimicrobial phase (with PI 3 µM) | Later switches | Frame every |
| --- | --- | --- | --- | --- | --- |
| Continuous polymyxin B | Figs 1, 2 | LB 60–72 h; GM10/glc 5 h | GM10/glc + PMB 20 µg $ml^{-1}$ to the end | — | 1.5 h (repeats 1–3), 1 h (4, 5) |
| Nitrogen switch, 48 h | Fig. 3a–e | LB; GM10/glc 5 h | GM10/glc + PMB 20, 48 h | GM3a/glc + PMB 20 to the end | 1.5 h |
| Nitrogen switch, 90 h | Fig. 3a–e | LB; GM10/glc 5 h | GM10/glc + PMB 20, 90 h | GM1a/glc + PMB 20 to the end | 1.5 h |
| Carbon switch | Fig. 3f–j | LB | GM10/rhamnose + PMB 20 to the end (no adaptation step) | — | 1.25 h |
| Nitrogen cycling | Fig. 4 | LB; GM10/glc 5 h | GM10/glc + PMB 20, 91.5 h | GM1a 27 h; GM10 24 h; GM1a 45 h; GM10 28.5 h (all + PMB 20; 216 h in total) | 1.5 h |
| Polymyxin B doses | Fig. 5a | LB; GM10/glc 5 h | GM10/glc + PMB 4, 10, 20, 30, 40, 50 or 100 µg $ml^{-1}$ to the end (20: repeat 1 of Fig. 1) | — | 1.25 h (20 µg $ml^{-1}$: 1.5 h) |
| Chlorhexidine | Fig. 5b,e | LB 5 days; GM10/glc 6 h | GM10/glc + CHG 0.001% (2× MIC) or 0.0025% (5× MIC) (v/v of the 20% stock; about 2 and 5 µg $ml^{-1}$), 52.5 h | GM1a/glc + CHG to the end (one lane per dose; the other kept in GM10) | 1.5 h |
| Kanamycin | Fig. 5c,d,f | LB; GM10/glc 5 h | GM10/glc + kanamycin 30, 40 or 50 µg $ml^{-1}$ (one per channel) to the end | — | 1.5 h |
| CFT073 | Extended Data Fig. 5 | LB 72 h; GM10/glc 5 h | GM10/glc + PMB 20; first 45 h analysed | — | 1.5 h |
| Filter chip | Fig. 6 | LB 42 h (bottom: PBS, 470 µl $h^{-1}$); GM10/glc 3 h (bottom: PBS) | Main: GM10/glc + PMB 20; bottom: GM10 without glucose + PMB 20; 72 h (to 117 h) | Main: GM1a/glc + PMB 20; bottom: GM1a without glucose + PMB 20; 27 h (to 144 h) | 1 h |
